# Molecular interrogation of Patescibacteria reveals an unprecedented transcriptional regulator that underpins the epibiotic life cycle

**DOI:** 10.64898/2026.12.01.770337

**Authors:** Billy Ngo, Otari Chipashvili, Pooja Srinivas, Pallabi Basu, Poonam Kumari, Chungyu Chang, Larry A. Gallagher, Samira Heydari, Isabella Malick, Jun Liu, Hung Ton-That, Simon L. Dove, S. Brook Peterson, Joseph D. Mougous

**Affiliations:** Department of Microbial Pathogenesis and Microbial Sciences Institute, Yale University, New Haven, CT, USA; Department of Microbiology, University of Washington, Seattle, WA, USA; Division of Infectious Diseases, Boston Children’s Hospital, Harvard Medical School, Boston, MA, USA; Division of Oral & Systemic Health Sciences, School of Dentistry, University of California, Los Angeles, California, USA; Molecular Biology Institute, University of California, Los Angeles, California, USA; Department of Microbiology, Immunology & Molecular Genetics, University of California, Los Angeles, California, USA; Howard Hughes Medical Institute, Yale University, New Haven, CT, USA

## Abstract

The investigation of non-model organisms holds promise for discovering new molecular mechanisms. Prevalent among microbial dark matter are the Patescibacteria, whose few cultivated members live as epibionts on the surface of Actinobacteria and appear to alternate between host-seeking and host-feeding forms. Here we combine systems, genetic and biochemical approaches to dissect this peculiar life cycle. Proteomes of separated seeker and feeder populations reveal functional specialization and suggest a metabolic conservation strategy in which transcriptionally and translationally quiescent seekers retain the machinery needed to transition rapidly to feeders upon host engagement. Time-resolved transcriptomics of synchronized cells show that this transition unfolds in discrete waves of functionally linked genes. Among the feeder-induced genes is *slpA*, which encodes an unprecedented and essential, phylum-restricted transcription regulator. Unlike previously characterized repressors, SlpA directly competes with the housekeeping sigma factor by binding -10 and -35 promoter elements, controlling a large regulon enriched for early-feeder genes. We show that one SlpA target is an adhesin that localizes to the host interface and binds permissive hosts, likely helping to establish the synapse necessary for productive infection. Our findings reveal the regulatory program that drives differentiation in Patescibacteria and show its reliance on a previously undescribed mechanism of gene regulation in bacteria – highlighting the utility of interrogating divergent non-model organisms.

## Introduction

Patescibacteria are a diverse and ubiquitous bacterial phylum that diverge substantially from well-characterized organisms^1^. Bacteria from this clade are characterized by small cells with reduced genomes lacking genes for many essential biomolecules, indicating they must obtain crucial building blocks from other organisms^2^. The majority of the Patescibacteria reliably cultivated in the laboratory to date derive from the class Saccharimonadia^3–9^. Saccharibacteria cannot be propagated in pure culture; rather, they grow epibiotically and in a strain-specific manner on Actinomyces^3–5,7–9^. The molecular mechanisms underlying this unique growth mode remain largely unexplored. However, the recent development of genetics in this Saccharibacteria has paved the way for its experimental dissection^8^.

Laboratory cultures of Saccharibacteria reveal an apparent biphasic life cycle^8,9^. Growth and cell division of these bacteria are observed only in host-attached cells. Progeny, released by polar budding, are motile and remain viable but non-replicative in the absence of a host. Upon host attachment, these cells initiate a new round of growth and asymmetric cell division. The contrasting physiologies of these growth phases suggest Saccharibacterial cells undergo substantial differentiation. However, this process has not been investigated and the reduced genomes of Saccharibacteria lack orthologs of known regulators of bacterial differentiation.

At a superficial level, aspects of the Saccharibacterial life cycle are not unprecedented. Perhaps the best characterized obligately biphasic bacterium is *Caulobacter crescentus*^10,11^. Like Saccharibacteria, *C. crescentus* cycles through a non-replicative, motile phase (swarmers). When swarmer cells encounter a surface, they produce an adhesin-tipped stalk from their non-flagellated pole, shed their flagella, and produce swarmer cell progeny. As in Saccharibacteria, this occurs through asymmetric cell division, and multiple swarmers are produced from one stalked cell. The life cycle of the predatory bacterium *Bdellovibrio bacteriovorus* resembles that of Saccharibacteria in alternating between a non-replicative, motile growth state (attack phase) and a replicative phase that requires another bacterium to supply essential nutrients^12^. Unlike Saccharibacteria, *B. bacteriovorus* replicates within the prey cell periplasm, where it first elongates, then synchronously divides by fission into a variable number of progeny^13^. Finally, the obligate intracellular human pathogen *Chlamydia trachomatis* cycles between a non-replicative phase known as elementary bodies, which survive extracellularly, and reticulate bodies that produce offspring in the human host cell cytosol^14^. Elementary bodies and planktonic Saccharibacteria must both have a means of maintaining their viability in the absence of host-supplied nutrients, and require a means of recognizing and binding appropriate hosts.

The limited nature of the parallels between the Saccharibacteria life cycle and that of other biphasic bacteria, combined with the phylogenetic distance separating Saccharibacteria from these organisms, suggests that the Saccharibacteria life cycle is mechanistically distinct. In this study, we provide several lines of evidence that host-attached and unattached Saccharibacteria represent discrete, differentiated cell states, which we refer to as feeders and seekers, respectively. We identify an unprecedented global transcriptional repressor that plays a key role in mediating the transition between the two states, and provide evidence that a cell surface protein under its control contributes to host infection as an adhesin activated following initial host cell engagement. This work reveals unique molecular mechanisms underlying the biphasic life cycle of epibiotic parasites.

## Results

### The Saccharibacteria life cycle includes multiple phenotypically distinct states

Previous studies suggest that Saccharibacteria exhibit a biphasic life cycle (Fig. 1A)^8,9^. Nascent cells, which we herein term “seekers,” appear as small, non-divisional, highly motile, and prey seeking. Upon successful engagement, seekers appear to differentiate into larger host-adhered, replicative cells, herein termed “feeders.” Using time lapse microscopy, we visualized two species of Saccharibacteria constitutively expressing green fluorescent protein (GFP), *Southlakia epibionticum* (*Se*) and *Nanosynbacter lyticus* TM7x (*Nl*), in co-culture with permissive hosts, *Actinomyces israelii* (*Ai*) and *Schaalia odontolytica* (*So*), respectively (Fig. 1B, Supplemental Movies 1–5). In both *Se–Ai* and *Nl–So* co-cultures, we observed diffraction-limited motile cells engaging hosts, ceasing motility, increasing in fluorescence, and budding additional diffraction-limited motile cells.

**Figure 1.**
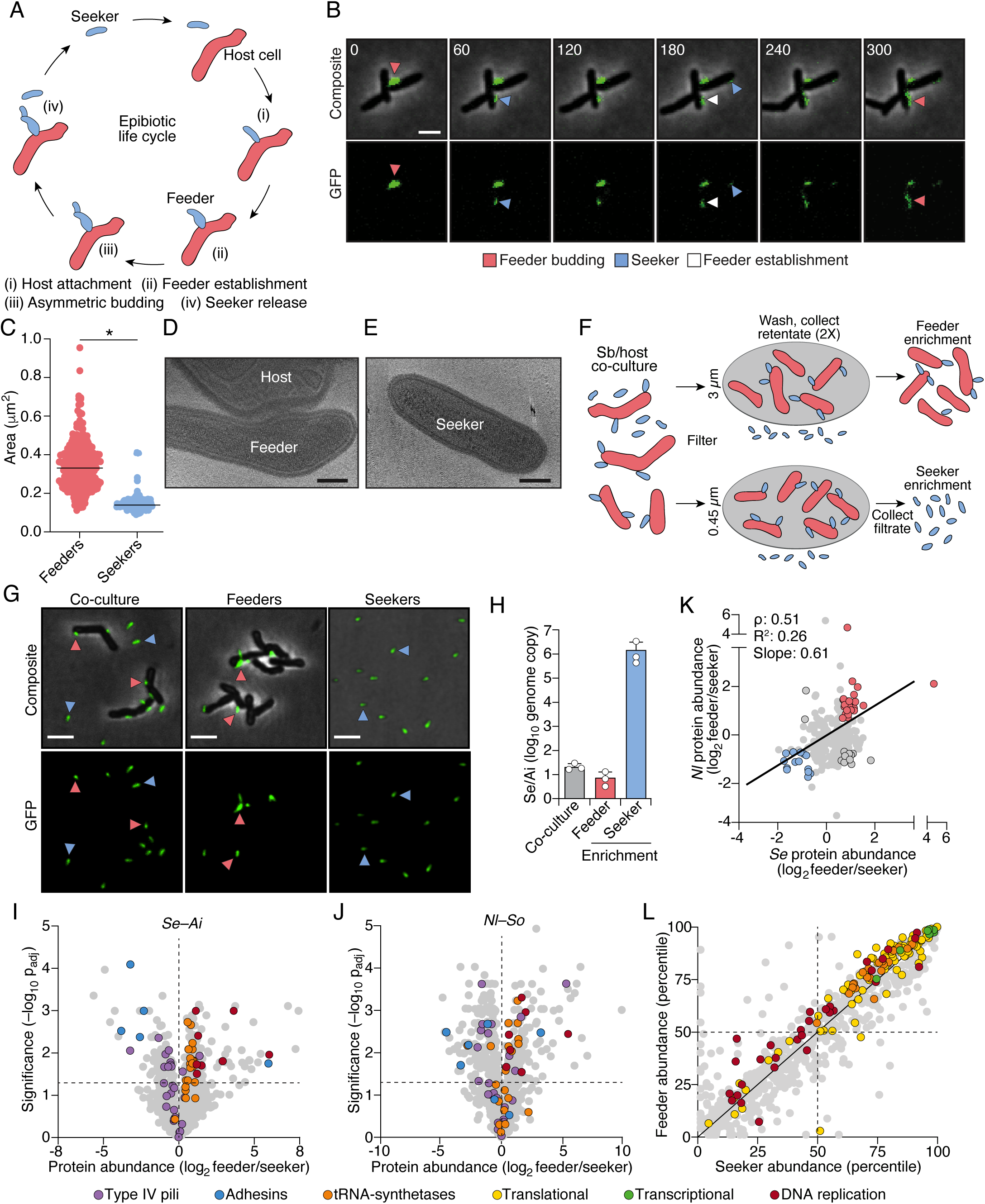
The Saccharibacteria life cycle includes multiple phenotypically distinct states. A) Outline of the lifecycle of Saccharibacteria as previously reported^8,9^.B) Fluorescence and phase contrast composite micrograph stills captured at the indicated time point (minutes post-initiation) of live cell time lapse microscopy analysis of constitutive sfGFP-expressing *Se* growing on *Ai*. Scale bar 2 µm. See Supplemental Movie 1 for wider field of view time lapse video. C) Area quantification of *Se* attached cells (feeders) and unattached cells (seekers) from cryo-electron micrographs of *Se–Ai* co-cultures. Mean and individual datapoints are shown, n = 273 for feeders, n = 225 for seekers. *p < 0.0001, 2-tailed Welch’s t-test. D,E) Electron tomogram reconstructions from cryoET showing a representative *Se* feeder cell attached to host *Ai* (D) and an unattached *Se* seeker cell (E). Scale bar 200 nm. See Supplemental Fig. 1A for example cell masks. F) Schematic depicting filtration-based method for separating host-attached Saccharibacteria feeders from free seekers (see Methods). G) Fluorescence and phase-contrast micrographs of *Se* constitutively expressing sfGFP before (co-culture) and after feeder and seeker enrichments. Phase and GFP channel composite (top) and GFP only channel shown (bottom). Red arrows indicate feeders, blue arrows indicate seekers. Scale bar 2 µm. H) qPCR quantification of *Se* and *Ai* genomes before (co-culture) and after enrichment for the specified populations. *n* = 3 biological replicates. I–J) Volcano plots comparing differences in abundance of proteins as measured by average fold-change (FC) in normalized mass spectrometry intensity for feeder vs seeker populations of *Se* samples grown in co-culture with *Ai* (I) or *Nl* grown in co-culture with *So* (J). *n* = 4 biological replicates. All identified candidate adhesins, tRNA-synthetases, type IV pili proteins, and significant feeder-associated replication proteins are highlighted. Missing values were imputed with a log_2_-transformed down-shifted normal distribution (1.8 SD from the mean, width 0.3 SD). Dashed lines indicate p < 0.05 and log_2_FC = 0. K) Comparison of the fold change in abundance between feeders and seekers of abundant (50^th^ percentile, n = 213) proteins with orthologs in both *Se* and *Nl*. Average values shown calculated from 4 biological replicates in each cell state in each species; line indicates best fit by linear regression. Pearson ρ correlation analysis was performed on 53 highlighted proteins with ||log_2_FC|| enrichments above the median (p < 0.0001). L) Comparison of relative protein abundance (percentile based on average mass spectrometry intensity values, *n* = 4) in *Se* feeders and seekers.

Given our inability to confidently distinguish increased brightness and growth at this scale, we further interrogated *Se*–*Ai* co-cultures by cryogenic electron microscopy (cryoEM). Cell area measurements revealed that *Se* cells undergoing extensive contact with host cells are approximately two-fold greater in area than isolated *Se* cells (Fig. 1C, Supplemental Fig. 1A). We also examined *Se*–*Ai* co-cultures using cryogenic electron tomography (cryoET), which provided improved detail of the morphological differences between attached and unattached *Se* (Fig. 1D, E, Supplemental Fig. 1B). Using this method, we noted another reproducible feature of attached *Se* cells; swelling of both the host-proximal and -distal sides of the *Se* cell body at the site of host contact. This feature, indicative of cell envelope remodeling, further distinguishes host-attached and unattached cells. In total, these gross morphological data provide evidence that *Se*–*Ai* and *Nl*–*So* exhibit a biphasic life cycle composed of distinctive seeker (unattached) and feeder (host-attached) cells.

### Transcriptional reprogramming in feeders mediates production of seeker proteins

We next sought to define the molecular differences underlying the distinct cellular functions associated with seekers and feeders. Toward this end, we devised a filtration-based approach to separate the two populations that exploits both the substantial size difference of seekers and hosts and our observation that feeders adhere tightly to hosts (Fig. 1F). Indeed, attempts to separate feeders and hosts using chemical, enzymatic, or physical methods, individually or in combination, have proven unsuccessful in our laboratory. Applying this approach to the *Se*–*Ai* system, we achieved seeker populations highly depleted of host cells, and populations of host-attached feeder cells devoid of seeker cells (Fig. 1G,H, Supplemental Fig. 1C–E).

With this separation method in hand, we performed semi-quantitative cellular proteomic analyses on purified seeker and feeder cell populations of *Se*–*Ai* and *Nl*–*So*. In line with the pronounced phenotypic distinctions between seekers and feeders, we found many proteins significantly enriched in one of the two cell states (Fig. 1I, J, Supplemental Fig. 1F, Supplemental Table 1). If the enrichment patterns we observed are biologically meaningful, we reasoned that they should be conserved among orthologous proteins of the two Saccharibacteria species. Indeed, among the 213 most abundant orthologous proteins (≥ 50^th^ percentile), we found a significant correlation in enrichment values across species (Fig. 1K, ρ = 0.51, p < 0.0001). These data show that seeker and feeder enrichment patterns are broadly consistent across two Sb species, and they further suggest that the apparent biphasic life cycle of Sb reflects discrete developmental states.

We next examined whether specific functional categories of proteins are enriched in feeder versus seeker populations. Several proteins associated with DNA replication, including the replication initiating protein DnaA, the two DNA gyrase subunits GyrA and GyrB, and a predicted ParB domain-containing chromosome partitioning protein, are enriched in both *Se* and *Nl* feeders (Fig. 1I, J). This finding is consistent with the observation that feeders represent the replicative state for Saccharibacteria. It is further notable that DnaA abundance serves as an important determinant of replication initiation in *Caulobacter*^15^. Aminoacyl-tRNA synthetases are also consistently enriched in feeders (17 of 18 in *Se* and 12 of 18 in *Nl*, Fig. 1I, J). In other bacteria, aminoacyl-tRNA synthetase levels are sensitive to growth rate, which prevents inappropriate induction of the stringent response during the increase in protein synthesis accompanying nutrient upshifts by avoiding the accumulation of uncharged tRNAs, a common starvation signal^16^.

In seekers, where motility is required for trafficking to and engaging with a host^9,17^, type IV pili (T4P) components are enriched. In *Se*, 20 of 26 T4P proteins are more abundant in seekers than feeders, and 14 of 25 T4P proteins are seeker-enriched in *Nl* (Fig. 1I, J). By comparison, just one and four T4P proteins in these organisms are enriched in feeders, respectively. Contrasting with the aminoacyl-tRNA synthetase enrichment in feeders, the translation throttle protein EttA, which inhibits translation when ATP levels are low^18^, is seeker-enriched in both species (Supplemental Table 1). Nearly all candidate adhesins identifiable in the genomes of both organisms are also enriched in seekers (4/5, *Se*; 5/7 in *Nl*), indicating these cells are specialized for strong adhesion to host cell surfaces. Of note, the remaining candidate adhesins we identified are, conversely, feeder enriched, suggesting a handoff of adhesins may occur between initial host attachment and establishment of long-term contact required for stable infection. In total, these enrichment patterns broadly match the phenotypic differences we observe between Saccharibacteria cell states.

Despite the proteomic differences between feeder and seeker populations, we noted that many abundant proteins are present at similar levels in both cell types (Fig. 1L). Interestingly, these include proteins involved in DNA replication, transcription and translation – processes that are evidently or suspected feeder cell-associated. Saccharibacterial genomes do not encode the capacity to de novo synthesize nucleotides, amino acids, or phospholipids, explaining the observation that only feeders undergo division^2^. Taken together with the fact that their genomes also do not appear to encode the suite of importers necessary to scavenge these molecules from the environment, we reasoned that the replication, transcriptional and translational machinery in seekers are largely inactive. According to this model, the consistent abundance of these proteins across populations does not reflect their active deployment in both states, but rather could constitute a metabolic conservation strategy wherein proteins required in high abundance in the replicative state are preserved in seekers to conserve energy and enable rapid initiation of the developmental program upon host cell attachment.

One expected consequence of reduced transcriptional and translational activity is misalignment in the relative abundance of proteins and their corresponding transcripts in a population^19,20^. Thus, to probe our model, we performed transcriptomic analyses on separated feeder and seeker samples and compared these data to our proteomic assessments. This analysis revealed a protein–transcript correlation value in feeders in line with studies of other species during active growth (ρ = 0.52 in *Se*, ρ = 0.48 in *Nl,* Supplemental Fig. 1G)^19,21^. In contrast, protein and transcript abundance levels show little correspondence in seekers (ρ = 0.21 in *Se*, ρ = 0.08 in *Nl*), consistent with low translational and transcriptional activity. We further used quantitative reverse transcriptase PCR (qRT-PCR) to measure the relative levels of high-abundance transcripts in *Se* seekers and feeders (normalized by genome copy), which showed seeker transcripts present at two orders of magnitude below the abundance of the corresponding feeder transcripts (Supplemental Fig. 1H). Together, these findings indicate that the proteome and transcriptome of seekers are largely established prior to septation from feeders.

### Identification of a candidate regulator of differentiation in Saccharibacteria

If seeker proteins and transcripts are produced in feeders, we predicted that measuring changes in gene expression in synchronized feeders over time would provide insights into the mechanism underlying cellular differentiation in Saccharibacteria. To initiate this experiment, isolated seekers were combined with naïve host cells and allowed to attach for a brief period (10 min) before unattached cells were removed and an initial time point was collected (Fig. 2A). We acquired subsequent feeder samples through eight hours post-initiation, removing unattached seekers at each collection, and obtained transcriptional profiles for each sample through RNA sequencing. Quantification of the total *Se* population across the experiment indicated a gradual decline through four hours post-initiation, indicative of previously observed low productive seeker infection rates^8^. Robust replication was underway by the eight-hour time point (Fig. 2B).

**Figure 2.**
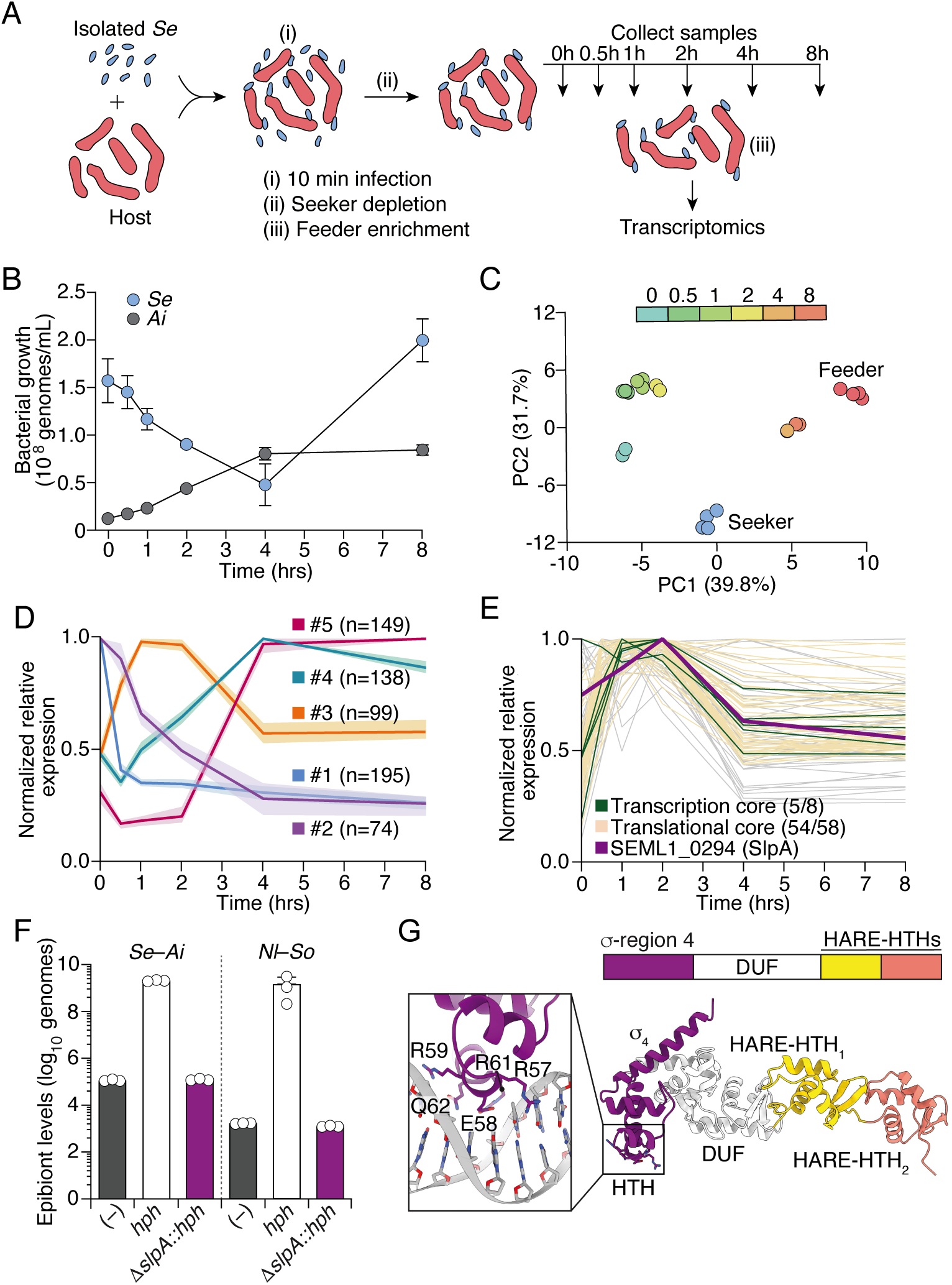
Time-resolved transcriptomic analysis of synchronized Saccharibacteria reveals multiple stages of transcriptional reprogramming in feeders. A) Schematic depicting experimental setup for establishing synchronized *Se* feeders and collection of samples for time course transcriptomic analysis. Centrifugation was used to rapidly remove the bulk of unattached seekers after establishment of the infection. Stringent seeker depletion employing filtration was used to obtain purified seeker populations for transcriptomic analysis. B) Growth (genome copies, determined by qPCR quantification) of *Se* and *Ai* following establishment of synchronized *Se* feeders as depicted in (A). Data represent means ± SD (*n* = 6 biological replicates). C) Principal component analysis of transcriptomics data obtained from samples collected the indicated hours post-establishment of synchronized *Se* feeders (*n* = 2–3) and from feeder or seeker enriched samples from unsynchronized *Se*–*Ai* co-cultures (*n* = 4). D) Normalized gene expression profiles identified by k-means clustering of transcriptomic data obtained from synchronized *Se* feeders. Lines represent profile means; shading indicates 95% confidence intervals. E) Normalized expression levels of individual genes clustered into expression profile 3 (transient peak, n = 99). Lines representing genes not falling within the indicated categories are colored grey. F) Quantification of *Se* (left) and *Nl* (right) levels in co-culture with *Ai* or *So,* after 5 serial passages with hygromycin selection. Co-cultures were incubated with no DNA (– control) or dsDNA cassettes for inserting a hygromycin resistance gene into a neutral site (*hph*) or replacement of *slpA* with *hph* (Δ*slpA*::*hph*). Data represent means ± SD (*n* = 3 biological replicates). G) Domain architecture and AlphaFold3-derived structural model of *Se* SlpA. The inset shows putative DNA interacting residues conserved between SlpA and region 4 of σ^70^.

Principal component analysis (PCA) of the gene expression profiles we obtained revealed a substantial shift between the seeker sample and the initial time point, indicating extensive transcriptional remodeling had already occurred in the course of the ∼40 minutes from addition of seekers to host cells and collection of the first sample (Fig. 2C). We also observed a large shift between the two- and four-hour time points, with the four- and eight-hour samples clustering with our feeder dataset. Together with the growth curve data indicating *Se* genome copies increase between 4 and 8 hours, we interpret these results to indicate that the four- and eight-hour samples represent established feeders actively producing progeny, whereas earlier samples capture the changes required to transition from seeker to feeder.

To identify genes with shared temporal dynamics, we grouped the transcript abundance profiles of all genes across the six time points after infection using k-means clustering. This yielded six distinct expression profiles (1. rapid decline, 2. delayed decline, 3. transient peak, 4. gradual induction, 5. late induction and 6. bimodal) that remained stable under bootstrap resampling (mean adjusted Rand index ≈0.97 for k ≤ 6) (Fig. 2D, Supplemental Table 2, Supplemental Fig. 2A-E). Profile 1 consists of transcripts with highest expression at the first sampling point and low expression levels thereafter (n=195). We found this group is significantly associated with transcripts enriched in seekers, suggesting this profile represents transcripts carried over from the seeker phase that are not produced in early feeders (Supplemental Fig. 2A). The proteins encoded by these transcripts are not significantly associated with either cell state. In contrast, delayed decline transcripts, which are maintained at high levels through 0.5 or 1 hr post-infection before falling (profile 2) are enriched for feeder-associated proteins (Supplemental Fig. 2B). We hypothesize that profile 2 represents functions specifically important early in the feeder life stage. Feeder-enriched functions with this expression profile include the sole feeder-specific predicted adhesin in *Se*, multiple components of the type IV secretion system, an EPS biosynthesis gene cluster, and the Clp protease.

Three expression profiles for genes with initially low expression were present in our data (profiles 3, 4 and 5). Profile 3, consisting of transcripts displaying a transient peak at 1–2 hr post-infection, is significantly enriched for those encoding translation machinery components, including 49/51 ribosomal proteins, 2/4 elongation factors and 2/3 initiation factors (Fig. 2E). RNA polymerase subunit transcripts also displayed this profile, indicating that it is in this time frame that translation and transcription activity increases. Profile 4 displays a gradual rise in expression that peaks at four hours post-infection. Consistent with this time frame representing the onset of new seeker production, transcripts encoding feeder-enriched DNA replication proteins were among this group (Supplemental Fig. 2C). Strikingly, transcripts from profile 5 (expressed at low levels until four or eight hours post-infection) were strongly enriched for those encoding seeker-associated proteins, including 19/26 T4P components and three of four seeker-associated adhesins (Supplemental Fig. 2D). Also in this profile is the gene encoding the ribosome hibernation protein RaiA, which is frequently associated with reduced translation activity such as that observed in seekers^22^. Given that free seekers were removed at each sampling, this finding indicates that the machinery distinguishing seekers and feeders accumulates in nascent seekers prior to septation, thereby suggesting that cell polarity drives differential protein localization during *Se* development. Defining the mechanisms involved in this process will be an interesting area of future investigation, as *Se* lacks orthologous pathways responsible for daughter cell protein partitioning in other species^23^.

The progressive waves of gene expression we observed across the feeder lifecycle implied that transcriptional regulation plays an important role in Saccharibacteria differentiation. To identify candidate regulators in *Se* that could be mediating this process, we examined the expression profiles and characteristics of candidate transcription factors. A sole predicted transcription factor, SEML1_0294, displayed a transient expression peak at 2 hrs post infection (profile 3), when expression of the transcriptional and translational machinery also peaks (Fig. 2E). This protein, and its ortholog in *Nl* (TM7x_RS01225), are strongly feeder-enriched and we determined each is essential for growth in their respective species (Fig. 2F, Supplemental Table 1). The proteins display an unusual domain architecture; their N-terminal domains share significant structural and sequence homology to region 4 of σ^70^, including residues important for interaction with DNA ^24^, for which we named the protein sigma-like protein A (SlpA) (Fig. 2G). An intervening domain of unknown function that appears restricted to SlpA and its homologs connects this domain to tandem HARE-helix-turn-helix domains at the C-terminus. The HARE-HTH domain is poorly characterized. Bioinformatic studies predict it binds DNA, and it is also found in the non-essential δ subunit of RNAP in Firmicutes, which promotes recycling of stalled RNAP complexes^25,26^. Notably, while with few exceptions bacteria outside of the Patescibacteria encode at least one alternative sigma factor, extensive sequence and structural similarity searches failed to identify sigma factors in the *Se* genome beyond the housekeeping σ^70^ (*rpoD*). This led us to hypothesize that SlpA could represent a heretofore unexplored alternative means of coordinating bacterial gene expression.

### SlpA is a global repressor of genes active in early feeder cells

Given that SlpA contains protein domains linked to promoter binding (σ region 4) and interaction with the β′ subunit of RNAP (HARE-HTH)^24,26^, we reasoned that if SlpA is a regulator coordinating development across many loci, it could be acting in a sigma factor-like capacity to recruit RNA polymerase to promoters through an unprecedented mechanism. To test this, we performed immunoprecipitation assays (IP) with epitope-tagged SlpA, RpoC (the RNAP β′ subunit) and the canonical *Se* sigma factor RpoD, and identified interacting proteins by mass spectrometry (Fig. 3A, Supplemental Table 3). Given the feeder-association of SlpA and the low transcriptional activity in seekers, these assays were conducted on separated populations of each cell type. In feeders, we found that, as expected, each core RNAP subunit was enriched by IP with RpoD or RpoC. In contrast, we did not detect significant enrichment for SlpA in the RpoC IPs, nor were RNAP components enriched in the SlpA IP samples. In seekers, we found that enrichment for RNAP components by IP with RpoD or RpoC was substantially reduced, again consistent with low transcriptional activity in these cells. These results indicate that, contrary to our initial hypothesis, SlpA likely does not function by recruiting RNAP to promoters.

**Figure 3.**
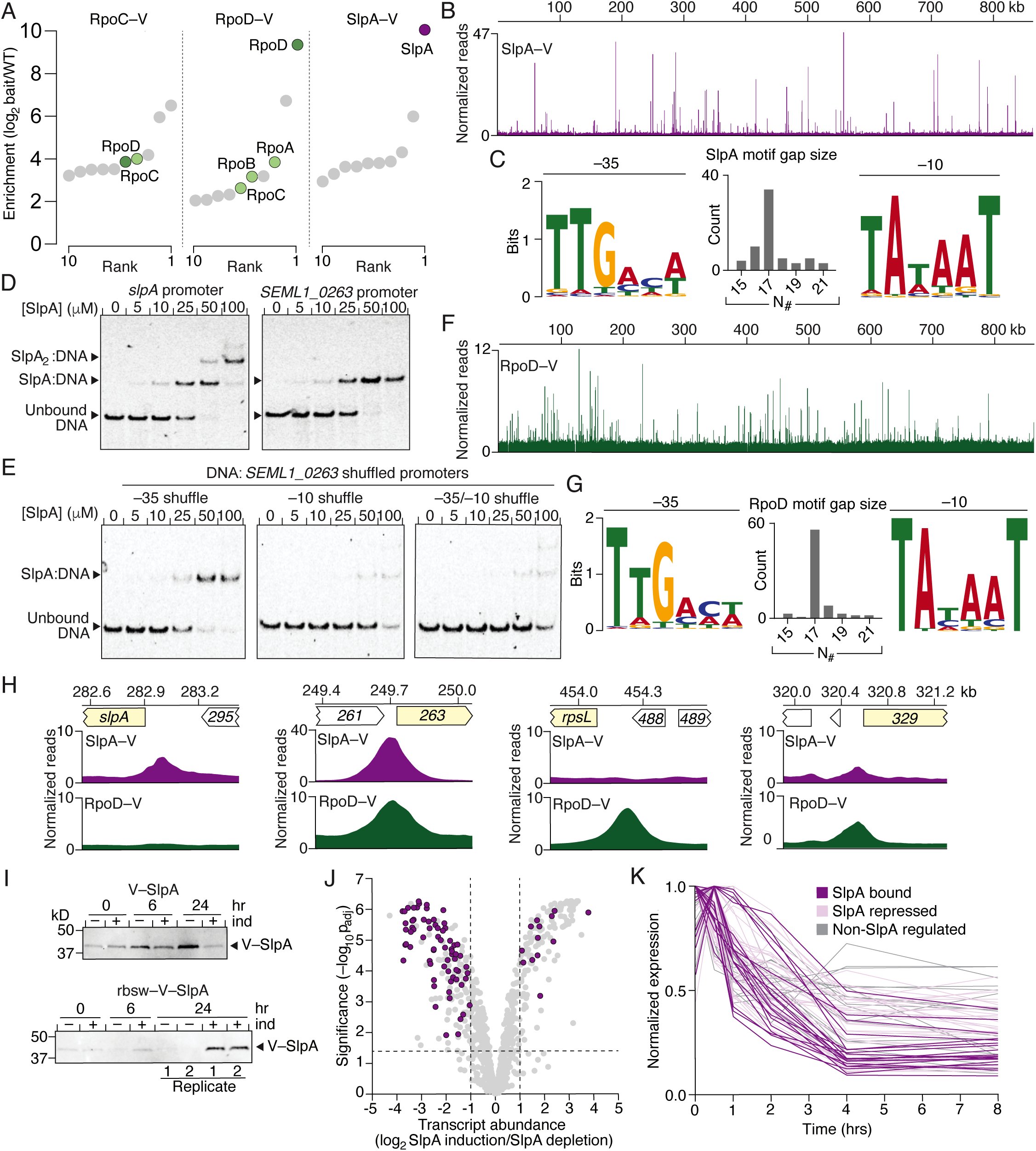
SlpA is an unprecedented global repressor that directly binds canonical promoter elements. A) IP-MS analysis of proteins interacting with the indicated epitope-tagged proteins expressed from native loci in *Se.* Average fold enrichment (*n* = 2) over untagged control samples is shown for the top 10 most enriched proteins. Missing values were imputed with a log₂-transformed down-shifted normal distribution (1.8 SD from the mean, width 0.3 SD). V, VSV-G epitope. B, F) Genome-wide map of normalized average read counts (*n* = 3) obtained from α-VSV-G-based ChIP-seq analysis of *Se* feeders expressing SlpA–V (B) or RpoD–V (F) from their native loci. C, G) Sequence logos of motifs identified by MEME analysis of 100 bp regions centered on SlpA–V (C) or RpoD–V (G) ChIP-seq peaks localized in intergenic regions upstream of genes. Histograms indicate the frequency of spacers of the indicated lengths between the -35 and -10-like motifs identified. D, E) Electrophoretic mobility shift assays (EMSAs) using varying concentrations of recombinant 6 × His–SlpA incubated with Cy5-conjugated dsDNA fragments containing the wild-type promoter regions from the indicated genes (D), or equivalent fragments with the -10, -35, or both elements sequence-shuffled (E). H) ChIP-Seq signal from *Se* SlpA–V (top) and *Se* RpoD–V (bottom) shown as averaged, normalized read counts at the promoter regions of the indicated genes (yellow). I) Western blot analysis of V–SlpA expression levels under native (top) or theophylline inducible riboswitch (bottom) control in *Se*–*Ai* co-cultures grown for the indicated periods with 0 (–) or 5 (+) mM theophylline. J) Volcano plot indicating transcript fold changes in *Se* expressing SlpA under theophylline inducible riboswitch control grown for 24 hours with 0 (SlpA depletion) or 5 mM (SlpA induction) theophylline. Average fold change and p-values calculated from 2 biological replicates. Genes located downstream of promoter peaks in the SlpA–V ChIP-Seq data (MACS3 fold enrichment ≥ 2), along with genes in the same operons, were considered part of the SlpA regulon (see Methods). SlpA regulon genes with statistically significant changes in expression greater than 2-fold are highlighted. Dashed lines indicate p < 0.05 and ||log_2_FC|| > 1. K) Normalized expression levels of individual genes clustered into expression profile 2 (delayed decline, *n* = 74). Genes within operons containing a promoter region associated with an SlpA–V ChIP-seq peak (SlpA bound) and those lacking detectable SlpA binding at their promoter but exhibiting significantly reduced expression upon SlpA-induction (SlpA-repressed) are indicated.

To assess whether SlpA interacts with DNA, we performed chromatin immunoprecipitation sequencing (ChIP-seq) with the VSV–G epitope tagged protein encoded at its native locus on the *Se* genome. For this experiment, we focused specifically on feeders, where SlpA is enriched. A conservative peak calling approach identified 110 candidate SlpA binding sites across the *Se* genome, 70% of which are localized within 300 bp of gene start sites (Fig. 3B, Supplemental Table 4). Included among these genes is *slpA* itself, suggesting SlpA is autoregulatory. Surprisingly, analysis of DNA sequences localized near SlpA peak summits failed to identify a signature regulatory sequence motif. Instead, SlpA peaks are associated with a motif that strongly resembles canonical -10 and -35 promoter elements (Fig. 3C). We found this motif in 64 of the 77 intergenic regions upstream of start codons where SlpA peaks were detected (Supplemental Table 4).

The strong association between the promoter elements typically recognized by RNAP and SlpA binding sites – together with the lack of evidence of any additional sequence elements linked to SlpA recognition – led us to hypothesize that SlpA represses gene expression by the unprecedented mechanism of binding directly to -10 and -35 elements and blocking RNAP–promoter engagement. To test this, we first asked whether the consensus sequence we identified is necessary and sufficient to mediate SlpA binding. SlpA was heterologously expressed and purified from *E. coli* (Supplemental Fig. 3A). Using electrophoretic mobility shift assays (EMSAs), we confirmed that purified SlpA directly interacts with multiple candidate promoters identified in our ChIP-seq analysis (Fig. 3D, Supplemental Fig. 3B). To understand how SlpA recognizes promoters, we shuffled the sequences of elements in the strongly SlpA-bound promoter upstream of SEML1_0263. Shuffling the -35 sequence, the element recognized by sigma region 4, had a modest impact on SlpA binding, mirroring observations of RNAP holoenzyme recognition of promoters with strong -10 elements^27^ (Fig. 3E). In contrast, shuffling of the -10 element or both elements simultaneously affected SlpA binding more significantly, largely abrogating promoter binding in both cases. These results suggest that SlpA specifically recognizes both the -35 and -10 sequences of *Se* promoters. Its region 4-like domain likely mediates binding to the -35 element, whereas one or both of the HARE-HTH domains likely recognize the -10 element.

To function as a global repressor, SlpA should compete with RNAP at the promoters it recognizes. To test this, we performed a second round of ChIP-seq experiments using epitope-tagged versions of the sole sigma factor in *Se*, RpoD, and RNAP subunit β′ (RpoC). For the RpoC experiment, we included a rifampicin treatment prior to cell lysis, which limits transcription elongation and has been employed previously to enrich RpoC at promoters^28,29^. We again focused on isolated feeders for these studies, reasoning that in a non-synchronized population, this sample would contain cells from across the feeder lifecycle as captured by our time course transcriptomic analysis. From these experiments, we identified 95 RpoD-associated peaks, 84% of which were localized to intergenic regions upstream of start codons (Fig. 3F, Supplemental Table 4). We expect this to be an underestimate of RpoD binding sites in the feeder population. The RpoC data suffered from high background signal related to our challenges identifying a permissive and accessible site for epitope tagging; nevertheless, 86% of the RpoC peaks identified overlapped with RpoD-targeted sites (Supplemental Fig. 3C).

Consistent with SlpA functioning as a repressor, we identified 33 promoter regions with ChIP-seq peaks for both SlpA and RpoD (Fig. 3H, Supplemental Table 4). We also identified numerous candidate binding sites targeted by only one of the two proteins (76 for SlpA and 44 for RpoD; Fig. 3H). This finding allowed us to search for sequence features that favor SlpA or RpoD binding. Interestingly, the consensus sequence we obtained for promoters favored by one or the other of the two proteins was nearly identical, with the sole difference lying in a slightly weakened -35 element associated with SlpA-favored sites (Fig. 3G). This finding suggests that one or more additional factors such as DNA topology or interaction with another protein underlie differences between SlpA and RpoD affinity. Altogether, our RpoD and RpoC ChIP-seq results support a model in which SlpA serves as a global regulator that competes with RNAP for binding directly at promoters across the genome.

We next sought to test whether SlpA functions *in vivo* to repress its target promoters. The essentiality of SlpA for growth precluded the generation of an SlpA knockout strain, and necessitated our development of a method for modulating gene expression levels in *Se*. Without characterized transcription induction systems in Saccharibacteria, we developed a riboswitch-based method for posttranscriptional gene regulation. We found that placing the synthetic, theophylline-responsive riboswitches B and E developed by Topp and colleagues under control of the strong *tuf* promoter from *Nl* yielded inducible expression of a nanoluciferase reporter gene in *Se* (Supplemental Fig. 3D)^30^. Riboswitch E drove higher overall expression levels at the expense of higher background, while B displayed nearly 5-fold induction levels at the highest inducer level, with negligible background detected. Given the relatively high levels of SlpA in *Se* feeders, we proceeded to generate a strain in which *slpA* expression is under the control of riboswitch E. Viability of the strain was maintained by its cultivation at an intermediate level of theophylline (0.2 mM). We conducted transcriptomic analyses of this strain after a fixed cultivation period under conditions of high theophylline (5 mM, high SlpA) or no theophylline (low SlpA) (Fig. 3I). A similarly prepared control population under native SlpA expression was included to identify transcriptional changes attributable to the inducer. Supporting the hypothesis that SlpA functions as a repressor of gene expression, the predicted SlpA regulon was significantly repressed at high theophylline levels (p < 0.0001, 98 genes significantly repressed, 53 not significantly altered) (Fig. 3J, Supplemental Fig. 3E, Supplemental Table 2). Unexpectedly, we noted a number of genes (n=43) within operons containing SlpA promoters that displayed significantly higher expression upon SlpA induction. Comparison of the sequence context of SlpA-induced and repressed promoters failed to detect significant differences. We also identified many genes with both higher and lower expression levels upon SlpA induction that we anticipate are not directly SlpA regulated. We speculate these expression changes are at least partly explained by the secondary effects of bona fide SlpA-regulated factors and by global changes in cellular physiology brought about by non-physiological depletion and over-production of SlpA.

Finally, to evaluate how SlpA-mediated gene expression influences differentiation, we examined the time course expression profiles of SlpA-regulated genes. Strikingly, we found that SlpA-repressed genes constitute 77% of profile 2 (delayed decline; p < 0.0001), and 70% of these are encoded within predicted transcriptional units with an upstream SlpA binding site identified by ChIP-seq (Fig. 3K). SlpA-repressed genes are also significantly enriched in profile 1 (rapid decline; p < 0.001) (Supplemental Fig. 3F). In contrast, genes induced upon SlpA induction are significantly enriched in profile 5 (late induction; p < 0.001, 64% of the profile) (Supplemental Fig. 3G). These findings, together with our proteomic analyses, support a model in which the low levels of SlpA in seekers promote expression of genes important for early feeders. As overall transcriptional activity rises, SlpA levels increase (expression profile 3), leading to direct repression of early feeder genes and autorepression of SlpA. Altogether, our results indicate that SlpA serves as an essential global regulator of differentiation in *Se* that represses gene expression by the unprecedented mechanism of directly binding canonical -10 and -35 promoter elements.

### Identification of an SlpA-regulated adhesin that localizes to the host–Saccharibacteria interface

Our model for the progression of *Se* differentiation posits that SlpA-regulated genes encode functions important early in the feeder life stage. We noted that one of the most strongly feeder-associated proteins in the SlpA regulon is SEML1_0329, the *Nl* ortholog of which (TM7x_RS01550) is also strongly feeder enriched (Supplemental Table 1). Inactivation of SEML1_0329 via replacement with a hygromycin resistance cassette yielded a strain with impaired fitness in competition with the parent strain containing the resistance cassette at a neutral intergenic site, supporting the importance of SEML1_0329 for *Se* growth (Fig. 4A). Structure modeling and domain architecture analysis of SEML1_0329, herein named SfhA (<u>S</u>accharibacteria feeder-<u>h</u>ost adhesin A), suggests it acts as an adhesin. SfhA is composed of an N-terminal Sec secretion signal followed by a globular domain of unknown function (aa 45-162), five repeats of a small disulfide bond-stabilized domain, and a C-terminal LPXTG signal sequence indicative of sortase-mediated cell surface anchoring (Fig 4B)^31^. Furthermore, SfhA is encoded adjacent to a predicted sortase. These features suggest that SfhA extends from the *Se* cell surface via a covalently anchored C-terminus, with its N-terminal domain positioned to make contact with the host. Together with its elevated transcription in early feeders (profile 2), these functions led us to hypothesize that SfhA adhesion to a host cell surface molecule is important for successful infection by *Se*.

**Figure 4.**
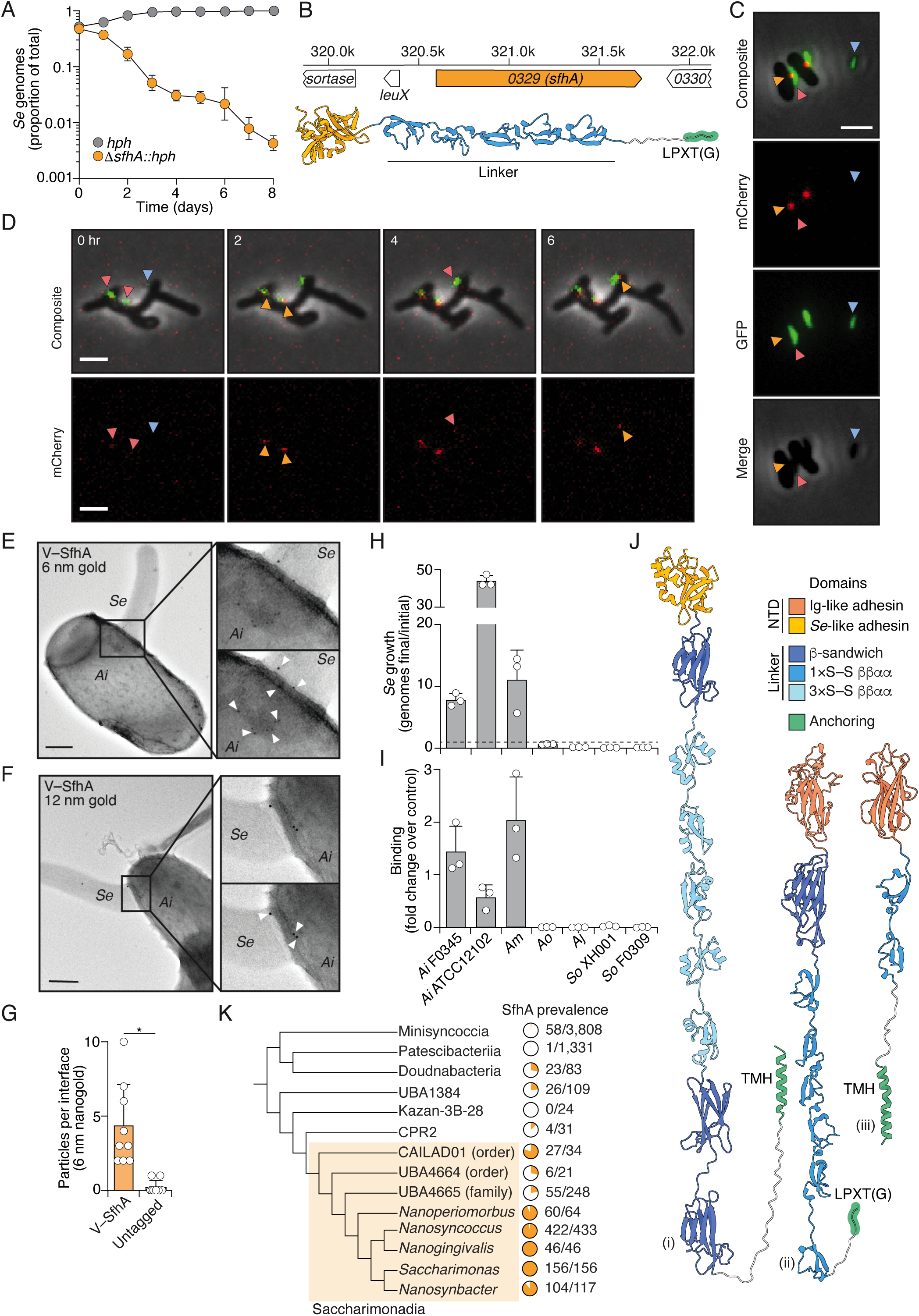
Identification of an SlpA-regulated adhesin that localizes to the host–Saccharibacteria interface. A) Relative proportion of the total *Se* genomes comprised of the indicated *Se* mutants (*hph*, strain with neutral site inserted hygromycin resistance gene; Δ*sfhA*::*hph,* replacement of *sfhA* with *hph*) grown in competition together with host *Ai.* Cultures were serially passaged every 48 hours via 1:5 dilution to fresh media supplemented with additional host *Ai.* Data represent means ± SD (*n* = 3 biological replicates). B) Genetic context (top) and AlphaFold3-predicted protein structure of SfhA (bottom). C) Fluorescence and phase contrast composite micrographs depicting feeder and seeker mutants of *Se* in co-culture with *Ai* hosts. Mutants express constitutive sfGFP and mCherry–SfhA. Red arrows indicate feeder cells, orange arrows indicate mCherry–SfhA fluorescent puncta, blue arrows indicate seeker cells. Scale bar 2 µm. See Supplemental Fig. 4A for wider field of view images. D) Fluorescence and phase contrast composite micrograph stills from live cell time lapse microscopy of mutant *Se* with constitutive sfGFP and mCherry–SfhA growing on *Ai*. Arrows colored as in (C). Scale bar 2 µm. See Supplemental Movie 6 for time lapse video. E, F) Negative stain transmission electron (TEM) micrographs of *Se* expressing V–SfhA attached to *Ai* and stained with α-VSV-G primary antibodies and secondary antibodies conjugated to 6 nm (E) or 12 nm (F) gold particles. Duplicate magnified insets are shown; arrows (bottom) indicate gold particles. V, VSV-G epitope. Scale bar 300 nm. G) Quantification of 6 nm gold particles per *Se*–*Ai* interface in negative stain TEM micrographs of *Se* expressing V–SfhA or an untagged *Se* control. Data represent means ± SD (*n* = 9 interfaces per group; *p = 0.0021, 2-tailed Welch’s t-test.) H, I) Quantification of *Se* growth (H) and *Se* SfhA N-terminal domain binding (I) on the indicated candidate host species (*Am*, *Actinomyces massiliensis*; *Ao*, *Actinomyces oris*; *Aj*, *Actinomyces johnsonii*). Growth represents the fold change in *Se* genome copies 48 hr after addition of purified *Se* seekers to each host relative to the initial copy number. Dashed line indicates *Se* growth ratio = 1. Binding represents the fold change in mean phycoerythrin (PE) fluorescence (PE-H) measured by flow cytometry (50,000 events) on the indicated strains incubated with recombinant 6 × His–SfhA^NTD^ and stained with PE-conjugated α-His antibodies, compared to antibody alone signal. Gating strategy shown in Supplemental Fig. 4D. Data in H and I represent means ± SD (n = 3 biological replicates). J) AlphaFold3 predicted structures of representative SfhA orthologs showing variable domain architecture. Proteins derive from (i) Saccharimonadia bacterium (GCA_040386175.1), (ii) *S. aalborgensis* MFFLLGPA_00299 (GCA_000392435.1), and (iii) Saccharimonadia bacterium (GCA_020631975.1). TMH, transmembrane helix. K) Prevalence of SfhA orthologs across a phylogenetic tree of groups within Saccharimonadia and the six nearest Patescibacteria classes. Colored circles indicate the presence of SfhA orthologs, as determined by BLAST search of *Se* (*Se*-like NTD) and *S. aalborgensis* MFFLLGPA_00299 (Ig-like NTD) SfhA sequences against curated high-quality genomes extracted from the GTDB (R232) (BLOSUM62, E-value ≤ 10⁻^5^). Fractions indicate the number of genomes containing SfhA homologs over the total genomes within each group. Only clades containing more than 10 representative genomes are shown.

To probe this hypothesis, we generated a GFP-labeled *Se* strain expressing mCherry immediately following the N-terminal Sec signal of SfhA from the native *sfhA* locus (*mC*–*sfhA*). Fluorescence microscopy imaging of this strain revealed a lack of detectable mCherry–SfhA in seekers, whereas feeders contain mCherry puncta localized exclusively to the *Se–Ai* interface (Fig. 4C, Supplemental Fig. 4A). Time lapse fluorescence microscopy experiments supported this localization pattern, and furthermore indicated that feeder-associated mCherry puncta appear subsequent to host cell binding (Fig. 4D, Supplemental Fig. 4A, Supplemental Movie 6–7). To investigate the localization of SfhA at higher resolution, we similarly generated a strain expressing SfhA bearing an N-terminal VSV-G epitope tag (*V–sfhA*). Transmission electron microscopy of immunogold-stained co-cultures of this strain with *Ai* revealed unambiguous clustering of gold particles localized to the *Se–Ai* interface that were not observed in control co-cultures using an *Se* strain expressing untagged SfhA (Fig. 4E-G, Supplemental Fig. 4B). Finally, to determine whether SfhA directly interacts with the host cell surface, we purified its N-terminal predicted adhesin domain and used flow cytometry to measure its binding to an assortment of Saccharibacterial host strains (Supplemental Fig. 4C, D). Interestingly, we observed binding to three *Actinomyces* strains able to support growth of *Se*, whereas binding to three related species that do not support *Se* growth was not detected (Fig. 4H, I). In sum, these findings point toward a role for SfhA in establishing critical contacts between *Se* and its host at the onset of feeder development.

The strong feeder-specific expression of SfhA in *Se* and *Nl*, together with our findings indicating a role for SfhA in host cell adhesion, raised the question of whether this protein plays a more broadly conserved role in host-cell binding among Patescibacteria.^32^ Using the SfhA sequence from *Se*, we searched for SfhA orthologs across all complete or high-quality metagenome assembled genomes from Patescibacteria available in the Genome Taxonomy Database (GTDB)^33^. Interestingly, predicted structural analysis of this initial set of SfhA orthologs revealed that they display variable domain architectures (Fig. 4J). We identified two distinct N-terminal domains among these proteins, each of which exhibits considerable sequence variability (*Se*-like or Ig-like, Supplemental Fig. 4E). This finding suggests that SfhA proteins vary in the target molecule they recognize on host cells, and thus that this protein may contribute to host tropism. We also found that the number and type of repeated units as well as the mechanism by which SfhA anchors to the Saccharibacteria cell surface are variable, the functional consequences of which are unclear. To determine the distribution of SfhA orthologs, we performed a second search using a representative SfhA ortholog (*S. aalborgensis* MFFLLGPA_00299) that contains the Ig-like NTD as a seed. This search, together with the initial search employing SfhA from *Se,* revealed that SfhA orthologs are prevalent throughout Saccharibacteria and are scattered across several other Patescibacteria classes (Fig. 4K). Overall, the ubiquity of SfhA orthologs suggests conservation in the mechanisms employed for establishing host cell infection across Saccharibacteria.

### SlpA conservation and regulon diversification in Patescibacteria

The finding that SlpA plays a central role in regulating differentiation in *Se* led us to hypothesize that its function is conserved in other Saccharibacteria species. Proteomic analyses demonstrated that SlpA is feeder-enriched in both *Se* and *Nl*, and we found the gene is essential for viability in both species (Supplemental Table 1, Fig. 2F). To investigate the conservation of the SlpA regulon across the two species, we performed ChIP-seq assays using an *Nl* strain expressing VSV-G-tagged SlpA from its native locus. Using the same peak calling strategy applied to the *Se* dataset, we identified 71 candidate SlpA binding sites across the *Nl* genome (Fig. 5A, Supplemental Table 4). As in *Se*, these sites are predominantly localized to promoter regions (77%), and SlpA-targeted genes represent a similar proportion of the genome in the two species (18%, *Nl*; 20%, *Se*). Additionally, the peak-associated consensus sequence identified by motif analysis in *Nl* matches that identified in *Se*, indicating a shared mechanism of competition with RpoD at promoters (Fig. 5B).

**Figure 5.**
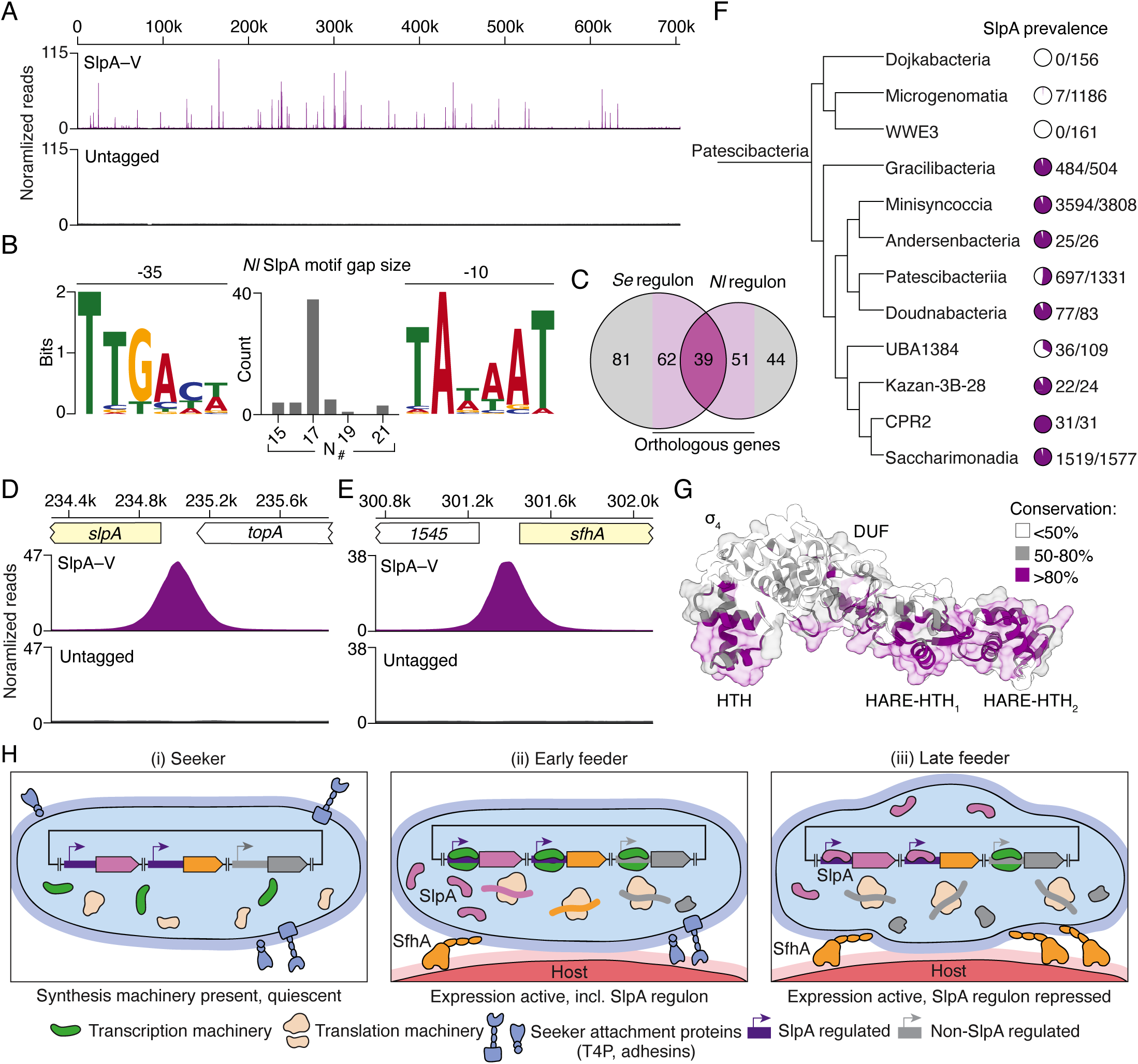
SlpA conservation and regulon diversification in Patescibacteria. A) Genome-wide map of normalized average read counts (*n* = 3) obtained from α-VSV-G-based ChIP-seq analysis of *Nl* expressing SlpA–V (top) or a control *Nl* population (bottom) grown in co-culture with *So*. B) Sequence logos of motifs identified by MEME analysis of 100 bp regions centered on *Nl* SlpA–V ChIP-seq peaks localized in intergenic regions upstream of genes (*n* = 55). Histogram indicates frequency of spacers of the indicated lengths between the -35 and -10-like motifs identified. C) Bar plot of the number of genes within the SlpA regulons of *Se* and/or *Nl*. Counts are colored according to whether a gene is unique to one species or has an ortholog in both. D, E) ChIP-seq signal from *Nl* SlpA–V (top) and an untagged control (bottom) shown as averaged, normalized read counts at the *slpA* (D) or *sfhA* (E) promoter regions. F) Conservation of SlpA across classes within Patescibacteria. Fractions indicate the number of genomes containing SlpA orthologs over the total genomes within each class. Classes containing more than 10 representative genomes are shown. G) Predicted structural model of consensus SlpA with residues colored by conservation across Saccharimonadia orthologs (n = 1,908). H) Model for the mechanism of global gene regulation by SlpA during the seeker, early attachment, and established feeder stages of the epibiotic life cycle.

Comparison of the SlpA-regulon across the two species identified a significant group of orthologous genes (39 of 152, p < 0.001) (Fig. 5C). Among these is *slpA* itself, indicating the autoregulation of SlpA is a conserved feature (Fig. 5D). The promoter for *sfhA* is also SlpA bound in both species, as are genes encoding several proteins involved in DNA repair, ribosome assembly and tRNA maturation (Fig. 5E, Supplemental Table 4). We also identified many genes for which orthologs are present in both species, but are only in the SlpA regulon in one (62 in *Se* and 51 in *Nl*). Finally, there were 81 and 44 apparent SlpA-regulated genes in *Se* and *Nl,* respectively, for which orthologs were not identified in the other species (Fig. 5C). These findings support our hypothesis that SlpA plays an important role in regulating differentiation across Saccharibacteria, but suggest the genes required during the early stages of infection vary across Saccharibacteria that infect different hosts.

To determine whether SlpA could be employed in gene regulation beyond Saccharibacteria, we investigated its distribution across bacteria. Structure similarity-based searches using Foldseek revealed that SlpA-like proteins are common in Patescibacteria (Supplemental Table 5). Outside of this phylum, proteins bearing structural resemblance to SlpA are highly sequence divergent and usually contain additional protein domains beyond those found in the Patescibacterial proteins, suggesting convergent evolution has led to co-option of the sigma region 4 and HARE-HTH domain combination for a variety of purposes. To more rigorously assess the distribution of SlpA orthologs across Patescibacteria, we used BLAST to search for SlpA homologs in the 9,065 complete genomes of Patescibacteria found in the GTDB^32^. This analysis revealed that SlpA orthologs are widespread across genomes from a monophyletic clade containing over half of the classes within the phylum (Fig. 5F). SlpA was not detected in a sister clade containing the remaining Patescibacteria classes, suggesting it originated subsequent to the divergence of the phylum. Of note, conservation analysis of SlpA orthologs from Saccharibacteria species indicates that the residues likely in contact with DNA are relatively conserved compared to other regions in the protein, raising the possibility that variation in the non-DNA binding surface of SlpA mediates differential interaction with other binding partners, potentially explaining the variable affinity of SlpA to seemingly indistinguishable promoters and the regulon differences between *Se* and *Nl* (Fig. 5G).

In total, our data lead us to propose a model for SlpA in regulating differentiation in Saccharibacteria (Fig. 5H). In seekers, which have low overall transcription and translation activity, SlpA levels are low. Upon encountering a host, transcription and translation is stimulated, and the SlpA regulon is expressed, driving establishment of a productive infection. As levels of SlpA rise in maturing feeders, the SlpA regulon is repressed, including *slpA* itself. Through mechanisms we have not yet elucidated, repression of the SlpA regulon occurs concomitantly with increased expression of the DNA replication and cell division machinery, followed by the production of proteins to be packaged into nascent seekers. We postulate that SlpA levels diminish in seekers, setting the stage for a new round of differentiation upon infection of a new host.

## Discussion

In this study, we provide mechanistic insight into the unusual epibiotic lifestyle of Saccharibacteria. Our work reveals that the lifecycle of these organisms consists of two distinct states that differ in many respects from those of previously characterized biphasic bacteria. We find that free-living seekers prioritize motility and are enriched in adhesins. This complement of functions resembles those enriched in the motile, non-replicative attack phase of *B. bacteriovorus*^33^. However, *B. bacteriovorus* attack phase cells actively transcribe genes encoding these functions, whereas we find that *Se* seekers have dampened transcription and translation activity^34,35^. This effect does not result simply from low levels of the transcriptional and translation machinery, as we find that the proteins required for these processes are maintained across both growth phases. Although specific regulatory mechanisms that minimize transcription and translation in Saccharibacteria seekers remain to be characterized, we note that an ortholog of the ribosome hibernation protein RaiA is induced in later feeders, when seeker-related proteins are induced, and an ortholog of EttA, a protein that inhibits translation under conditions of low ATP, is enriched in seekers^18,22^. In feeders, we show that several stages of transcriptional remodeling occur over the course of the cell cycle. The successive waves of gene expression observed in these cells are reminiscent of the transcriptional program that occurs in concert with the stages of the *C. crescentus* cell cycle^36^. However, *Se* does not possess orthologs of the central cell cycle regulators found in *C. crescentus*^11^. In contrast, our analysis of synchronized Saccharibacteria uncovered many proteins of unknown function with growth phase-specific expression profiles, suggesting previously undescribed cell cycle determinants are abundant and await characterization in these non-model organisms.

In addition to establishing the physiological differences between seekers and feeders, we report the discovery of an unusual global regulator of differentiation in Saccharibacteria, SlpA. At its C-terminus, SlpA contains tandem HARE-HTH domains. Although this domain was first recognized in 2012 and is found across all domains of life, it remains poorly characterized^25^. Bioinformatic predictions suggest the domain binds DNA and it was speculated to specifically recognize modified bases (e.g. methylated). This was based on the observation that vertebrate HARE-HTH domains are found in chromatin-associated ASXL proteins, which can be sensitive to epigenetic modification, and that some bacterial HARE-HTH domains are encoded adjacent to or fused with base modifying proteins and restriction enzymes. However, in other instances, bacterial HARE-HTH domains are clearly involved in manipulating the core transcriptional machinery, as we have observed for SlpA. Aravind and colleagues identified a group of bacterial proteins in which the HARE-HTH domain is present alongside domains resembling the α−CTD, and sigma regions 3 and 4^25^. Each of the RNAP elements in these proteins are implicated in binding DNA, which led the authors to speculate they could represent an unprecedented mechanism of regulating transcription. Perhaps the best characterized HARE-HTH domain is that found in δ, an RNAP subunit unique to Firmicutes. Functions attributable to this protein include promoting recycling of stalled RNAP complexes through interaction with the RNAP β′ subunit and influencing transcription through binding of DNA and RNAP α^26,37–39^. Our findings support a role for the HARE-HTH in DNA binding. We show that disruption of either the -10 or-35 element in SlpA-recognized promoters reduces binding, consistent with both its sigma region 4-like domain and at least one of its HARE-HTH domains making contact with DNA.

We find that SlpA interaction with promoter elements generally results in repression of gene expression. However, unlike typical transcriptional repressors in bacteria, SlpA does not appear to recognize a distinct sequence element. Instead, our *in vivo* binding motif analysis and *in vitro* DNA binding assays, which include promoter shuffled fragments, strongly suggest SlpA binds directly to -10 and -35 promoter elements. To our knowledge, this is an unprecedented mechanism of transcriptional repression in bacteria^40^. Our ChIP-seq experiments suggest that promoters vary in their affinity for binding by RpoD or SlpA, yet we were unable to identify sequence features that correlate with these differences. One possibility is that, like sigma 70 and sigma S in *E. coli*, RpoD and SlpA may differ subtly in their tolerance for deviations from consensus promoter sequences^41^. The prediction that HARE-HTH domains recognize modified bases suggests the intriguing alternative possibility that differential modifications (e.g. methylation) may distinguish SlpA and RpoD-targeted promoters^25^. Precedence for bacterial cell cycle regulators sensitive to DNA methylation status, including SeqA in *E. coli* and GcrA in *C. crescentus,* lends credence to this idea^42^. A third possibility is that as-yet unidentified interaction partners influence the affinity of SlpA for certain promoters. Interestingly, in addition to its HARE-HTH and sigma region 4-like domains, SlpA contains a small domain immediately C-terminal of the sigma 4-like region that lacks structural similarity to proteins outside of SlpA orthologs. This domain is a strong candidate for mediating protein–protein interactions that might influence the regulatory activity of SlpA, by tuning its occupancy at promoters or via other mechanisms.

Time course transcriptional analysis of Saccharibacteria seekers demonstrated that SlpA contributes to regulating differentiation by repressing genes whose expression peaks in early stages of the feeder phase. Correspondingly, our study also revealed seeker-specific proteins made in late-stage feeders; however, the regulators responsible for controlling late feeder protein expression remain unknown. Additionally, how seeker-specific proteins and the newly replicated chromosome partition to nascent seekers remains an open question. Given that seekers are produced by polar budding, it seems likely that polar localization is a key mechanism underlying this partitioning. Diverse mechanisms for directing proteins to the pole have been identified across bacteria^23^. These often involve use of a polarity landmark factor that identifies the pole and serves to recruit other proteins. Examples of these include DivIVA of *Bacillus subtilis,* which recognizes negatively curved membrane regions, and HubP/FimV proteins in Gammaproteobacteria, transmembrane proteins that contain a periplasmic, peptidoglycan-binding domain required for their polar localization^43–46^. In *C. crescentus*, polarity is enforced by the formation of polar biomolecular condensates of the aggregative protein PopZ^47–49^. While Saccharibacteria lack homologs of any of these proteins, we note that *Se* and *Nl* encode a number of proteins with varying abundance across the cell cycle that contain CHAP or LysM domains predicted to interact with peptidoglycan, along with other domains of unknown function. Given the precedent for peptidoglycan binding domain-containing proteins mediating polar localization, these proteins represent candidate polarity markers meriting further investigation^45,46^.

One feature of the Saccharibacterial life cycle appears to be a handoff between a suite of adhesins enriched in seekers and SfhA, an adhesin we find induced in early feeders. Notably, SfhA orthologs are broadly distributed across Saccharibacteria, whereas the seeker-enriched adhesins we identified are variable, with *Se* and *Nl* sharing only one of the seven candidates identified across the two species. This finding, together with the cell state-specific expression patterns we observed, suggests a model in which seeker-associated adhesins facilitate initial interaction with compatible host cells, triggering increased production of SfhA, which then establishes a second level of contact required for successful infection. This model has precedent in the literature from both bacterial–bacterial and bacterial–host interactions. The most analogous example is in *B. bacteriovorus.* Attack phase *B. bacteriovorus* cells display a large suite of mosaic adhesive trimer proteins, which mediate recognition of a wide range of prey cell surface structures^50^. Contact with prey cells triggers increases expression of the MIDAS-domain containing adhesin Bd0875, which localizes to the predator-prey interface by binding via its MIDAS domain to an unidentified prey cell surface ligand, and is required for bdelloplast invasion^51^. The surface molecule targeted by SfhA and the mechanism by which it facilitates infection remain unknown.

Altogether, this work represents a significant advance toward a molecular understanding of the epibiotic lifestyle of Patescibacteria. Bacterial repressors, which canonically bind to sequence elements adjacent to or overlapping with the core -10 and -35 promoter elements, were among the first sequence-specific DNA binding proteins characterized^52–56^. The discovery herein of a bacterial repressor that acts in a manner distinct from this paradigm thus underscores the value to basic biology of working in divergent, non-model systems.

## Acknowledgements

We thank Judit Villen and Ricard Rodriguez-Mias for help with mass spectrometry data acquisition and analysis; Marc Llaguno, Kangkang Song, and Wangbiao Guo for cryoEM and cryoET support, and members of the Mougous laboratory for helpful discussions. CryoEM data were collected at the Yale CryoEM Resource. Support for this work was provided by the National Institutes of Health (AI152421 to J.L, DE017382 to H.T.-T., AI143771 and AI189786 to S.L.D., and DE034843 to J.D.M.). B.N. is supported by a National Science Foundation Graduate Research Fellowship and P.S. was supported by a Washington Research Foundation Postdoctoral Fellowship. J.D.M. is an HHMI Investigator and holds the John F. Enders Professorship in Microbial Pathogenesis at Yale University.

## Methods

### Strains, media, and growth conditions

Bacterial strains used in this study are listed in Supplemental Table 6. *Ai* mono-cultures and *Se*–*Ai* co-cultures were grown in TSY media (30 g/L tryptic soy (Thermo Scientific) and 5 g/L yeast extract (Gibco/Thermo Scientific) supplemented with 5% CO_2_ at 37°C as previously described^8^. *Schaalia odontolytica* XH001 mono-cultures and *N. lyticus* TM7x–*So* XH001 co-cultures and co-cultures between *Se* or *Nl* and other host strains were grown at 37°C in microaerophilic conditions (BD GasPak EZ Campy Container System Sachets) in Brain Heart Infusion (BHI) as previously described^5^. All Saccharibacteria–host stocks were stored at a 10× concentration at -80 °C in 1 mL aliquots in the corresponding media supplemented with 12.5% (v/v) dimethylsulfoxide (DMSO). Co-cultures were started from frozen stocks by combining the thawed 1 mL aliquot with 9 mL media; 1 mL *Ai* overnight culture was added for starting *Se*–*Ai* co-cultures. To expand *Se*–*Ai* co-cultures to larger volumes required by experiments, 1 volume of co-culture was added to 8 volumes TSY and 1 volume *Ai* overnight culture and grown for 2 days with shaking at 150 rpm. *Nl*–*So* co-cultures were expanded by addition of 1 volume of co-culture into 9 volumes of BHI and grown for 1 day with shaking at 150 rpm.

### Genetic manipulation of *Saccharibacteria*

Saccharibacteria mutants were constructed using natural transformation as described previously^8^ with the modifications described below. Constructs were designed with >300 bp flanking arms for homologous recombination and ordered from Twist Bioscience as gene fragments (San Francisco, California). Transforming DNA sequences can be found in Supplemental Table 6. To transform *Se*, frozen stocks of *Se*–*Ai* co-cultures were thawed and combined 1:1 with an overnight culture of *Ai.* 150 μL of this suspension was aliquoted into a culture tube with 100 ng of transforming DNA, then incubated for 6 hours at 37 °C with 5% CO_2_. After this incubation, cultures were expanded to 3 mL with 9 parts TSY, 1 part *Ai* overnight culture, and 150 μg/mL hygromycin or 32 μg/mL trimethoprim, then incubated 2 days at 37 °C with 5% CO_2_. Cultures were then passaged every 2 days by 1:5 dilution into fresh media containing fresh host and the appropriate antibiotic, until the 5^th^ passage. Cultures were then passaged once at 1:1000 dilution then once at 1:5 before stocking. For *Nl* transformations, 150 μL of overnight *Nl* –*So* co-culture was combined with 100 ng transforming DNA. The mixtures were incubated under microaerophilic conditions (BD GasPak EZ Campy sachets) statically at 37°C for 6 hr, then diluted with 1 mL BHI containing 150 μg/mL hygromycin. Cultures were incubated under microaerophilic conditions statically at 37 °C and passaged daily 1:10 into BHI with 150 μg/mL hygromycin. For both *Se* and *Nl* transformations, aliquots were taken at each passage for qPCR quantification of Sb populations. Mutants were validated at the time of stocking by Sanger sequencing of amplicons containing the mutated region. For mutants made with trimethoprim selection (16 μg/mL), cultures were plated on TSYB and screened for clonal mutants as previously described^8^.

### Fluorescence and phase microscopy

Fluorescence and phase microscopy was employed for live cell time lapse microscopy, for assessment of seeker/feeder enrichment, and for visualizing mCherry–SfhA expression. Imaging was performed on an Eclipse Ti-E wide-field epi-fluorescence microscope (Nikon), equipped with an iXon Ultra EMCCD camera (ANDOR, Oxford Instruments) and X-cite LED (Excelitas) attenuated with an NG4 1.90 mm filter (Thorlabs) for fluorescence imaging. We imaged through either a Plan Apo λ 60× 1.4 NA, or a Plan Apo λ 100× 1.45 DM oil-immersion Ph3 objective (Nikon). The microscope was controlled by NIS-Elements (v4.30.02). For non-time lapse microscopy, 1 μL of epibiont-host co-cultures or samples following feeder/seeker enrichment were spotted onto a 3% (w/v) agarose pad made with PBS prior to imaging.

For live cell time lapse microscopy, purified mutant *Se* or *Nl* seekers were mixed with log phase host cultures and incubated at 37 °C in BHI media for 4–6 hours (*Ai* host in anaerobic conditions for *Se*, *So* host in microaerophilic conditions for *Nl*). Inside an anaerobic chamber, 1 μL of each sample was spotted onto a 3% (w/v) agarose pad made with BHI media supplemented with 0.4% glucose and 65 mM NaNO_3_ placed on a microscope slide, mounted with a coverslip, and sealed with glue. Time lapse series were captured at 20-minute intervals from slides incubated continuously at 37 °C in an environmental control chamber (Pathology Devices, Inc). For video processing, time lapse images were aligned using NIS-Elements and fluorescence signal was background-corrected by subtraction of mean fluorescence intensity of a cell-free region in each frame and a fixed fluorescence scaling was applied to all time points for a given time lapse using custom analysis software (https://github.com/billy-ngo/phase-fluor-microscopy-tool).

### CryoEM and cryoET sample preparation and data analysis

For cell size quantification in cryoEM micrographs, *Se*–*Ai* co-cultures were separated into feeder and seeker populations as described below. For freezing, 5 μL of either seeker-only or feeder–*Ai* cell suspensions were applied to Lacey carbon, Cu 300-mesh grids. For seeker cells, grids were blotted for 14 seconds under 90% relative humidity and plunge-frozen into liquid ethane using a GP2 plunge freezer (Leica). For the feeder–Ai samples, Triton X-100 was added at a final concentration of 0.01% immediately before blotting with the same parameters as above. Low magnification images (1250×) were acquired on a 200-kV Glacios electron microscope (Thermo Fisher Scientific). Saccharibacteria cell area was quantified using a custom quantification tool, Roulette (https://github.com/billy-ngo/Roulette-cell-area-tool).

For cryoET analysis of *Se*–*Ai* co-cultures, cells were mixed with 10-nm colloidal gold nanoparticles, applied to cryoEM grids (Quantifoil R2/2, Cu 300-mesh), and plunge frozen as described above. Tilt series were acquired using a 300-keV Titan Krios electron microscope (Thermo Fisher Scientific) operated at 300kV and equipped with a K3 direct electron detector and a GIF energy filter (Gatan) with a slit width of 20 eV. Data were collected with SerialEM^16^ in super-resolution mode at a nominal magnification of 42,000×, corresponding to a pixel size of 2.14 Å. Each tilt series was recorded from −48° to +48° in 3° increments as dose-fractionated movies of 10 frames per tilt, with a defocus of −4.8 to −5 μm and a cumulative dose of ∼65 e⁻/Å². Movies were corrected for beam-induced motion using MotionCor2^17^, and the resulting tilt series were aligned in IMOD^18^ using gold nanoparticles as fiducial markers. Binned 6× tomograms were reconstructed with Tomo3D^19^ using the simultaneous iterative reconstruction technique (SIRT)^20^.

### Seeker and feeder cell enrichment

To perform seeker cell enrichments, 1 L of co-culture (*Se*–*Ai* or *Nl*–*So*) was centrifuged at 6,000 × g for 10 minutes at 4 °C to pellet clumps and reduce filter clogging in downstream processing. The resulting supernatant was passed through a 0.45 μm filter. The flowthrough was pelleted at 15,000 × g at 4 °C for 1 hour. Pellets, containing seekers, were washed with PBS and pelleted for downstream analyses. For feeder cell enrichment, 100 mL of co-culture was vacuum filtered (3 μm pore size). Up to 20 mL of co-culture was processed per filter at a time to prevent clogging. Each filter was washed with an additional 20 mL PBS. Filters containing collected bacteria were removed from the vacuum filtration system and resuspended in 45 mL PBS. The resulting resuspension was filtered again through a fresh 3 µm pore size filter, washed, and resuspended again. The 45 mL resuspension was filtered through a 40 µm strainer to remove filter debris and centrifuged at 15,000 × g for 5 minutes at 4 °C to pellet cells. Supernatants were removed and pellets were collected for further processing.

Flow cytometry, qPCR, and microscopy were used to assess separation efficiency. For flow cytometry, size-based gating with side scatter (height) and forward scatter (height) detectors was performed on a Symphony A1 flow cytometer (Becton-Dickinson). Noise subtraction was performed by subtracting events in the Saccharibacteria and host-sized particle gates based on noise in a PBS-only sample prior to *Se* to host-sized particle ratio analysis. The gating strategy for separation efficiency is available in Supplemental Fig. 1C. For qPCR, 20 μL of sample following enrichment protocols and 100 μL initial co-culture were collected and treated with 250 U benzonase and 2 mM MgCl_2_ for 30 minutes at 37 °C to digest external DNA resulting from lysed cells. EDTA was added to 5 mM and cells were pelleted and frozen at -80 °C. DNA was extracted from pellets and Sb and host population densities assessed by qPCR as described below.

### qPCR assays

Quantitative PCR (qPCR) was performed to quantify host and Saccharibacteria ratios for enrichment efficiency analysis, to quantify transcript abundance (RT-qPCR), to monitor transformations, to measure growth, and to determine host compatibility. For Sb and host population analyses, genomic DNA was isolated from frozen co-culture pellets using Instagene matrix (Bio-Rad) and qPCR with primers specific to each species of interest was performed using a CFX Connect Real-Time PCR Detection System (Bio-Rad). Reactions were performed in 20 μL volumes with 1× SsoAdvanced Universal SYBR Green Supermix (Bio-Rad), 300 nM each primer and 4 μL template DNA (primer sequences provided in Supplemental Table 6). Thermocycling conditions were 95 °C for 30 s followed by 35–40 cycles of 95 °C for 20 s, 60 °C for 30 s and fluorescence measurement. Melt curves were performed to verify product homogeneity. Absolute target sequence abundance was determined by comparison to duplicate standard curve reactions performed in parallel with each assay. The standard curve templates were whole genome extractions from host mono-cultures or purified seeker samples for Saccharibacteria which were quantified by Qubit to determine copy number (Invitrogen, ThermoFisher).

### Whole cell proteomics

Whole cell proteomic analyses were performed on separated seeker and feeder populations of *Se* and *Nl.* Following seeker or feeder cell enrichment as described above, samples were frozen at -80 °C. For processing, cells were resuspended in 1 mL lysis buffer (8 M urea, 75 mM NaCl, 50 mM Tris-HCl, pH 8.2), lysed by tip sonication (35% power, 6 × 15 s cycles, 5 s on, 1 s off, Qsonica Q500), and lysates clarified by centrifugation at 20,000 × g for 1 hr. Protein content in the supernatant was quantified using a Pierce BCA Protein Assay Kit (Thermo Fisher Scientific). Samples were reduced in 5 mM 1,4-dithiothreitol (DTT) for 25 minutes at 55 °C, cooled to room temperature, and alkylated using 14 mM iodoacetamide for 30 minutes in the dark. Alkylation was quenched by addition of DTT to 10 mM final concentration. Samples were diluted in 5 volumes of 25 mM Tris-HCl, pH 8.2, CaCl_2_ was added to 1 mM, and protein was digested at 37 °C overnight with 4 μg/ml trypsin. All subsequent steps were performed with mass spectrometry-grade reagents. Digestion was halted with trifluoroacetic acid (TFA, 0.4% final v/v), samples were centrifuged 10 minutes at 20,000 × g, and supernatants containing 40 μg total peptides were then applied to MCX StageTips^21^ that had been preconditioned with 100 μL methanol, 50 μL acetonitrile (ACN), 50 μL 75% ACN + 5% NH_4_OH, 50 μL 75% ACN + 0.5% acetic acid, and 100 μL 0.1% TFA. StageTips were washed with 100 μL 0.1% TFA, 50 μL 75% ACN + 0.5% acetic acid, and 50 μL 0.5% acetic acid. Samples were eluted with 60 μL 75% ACN + 5% NH_4_OH. All samples were dried using an SPD1030 SpeedVac (Thermo Fisher Scientific) and resuspended in 30 μL 5% ACN + 3% formic acid in water. Samples were analyzed by LC-MS/MS as previously described using a Lumos Fusion Orbitrap Mass Spectrometer (Thermo Fisher Scientific)^57^.

Resulting spectra were mapped to reference proteomes and analyzed using the MaxLFQ algorithm^22^ in the MaxQuant software (V2.6.1.0)^23^, using default settings. Normalized peptide abundances were calculated using intensities. Protein groups quantified in at least three of four replicates of at least one cell type were retained. Missing values were imputed from a log_2_-transformed normal distribution down-shifted by 1.8 SD from the mean and with a width of 0.3 SD via the previously described Perseus methodology with NumPy v2.4^58^. Two-sided Welch’s t-test with Benjamini–Hochberg multiple-testing correction was applied to determine significance.

### Transcriptomics

Cell pellets to be processed for transcriptomic analyses were resuspended in 1 mL RNAprotect (Qiagen) and pelleted at 15,000 × g for 15 minutes at 4 °C. Samples were stored at - 80 °C and shipped on dry ice for processing by SeqCenter (Pittsburgh, PA). Per the SeqCenter protocols, RNA was extracted with ZymoBIOMICS™ Quick-RNA Miniprep Kit (Zymo Research, R1055). Samples were eluted into a final volume of 40 μL. Samples were DNase treated with Invitrogen DNase (RNase free). Library preparation was performed using Illumina’s Stranded Total RNA Prep Ligation with Ribo-Zero Plus kit and 10 bp unique dual indices (UDI). Libraries were sequenced on a NovaSeq X Plus, producing paired-end 150 bp reads. Demultiplexing, quality control, and adapter trimming was performed with Illumina bcl-convert (v4.2.4).

Read mapping was performed with HISAT2 (v2.2.1)^25^ (--rna-strandness RF --very-sensitive). Read quantification was performed using Subread (v.2.0.6) featureCounts functionality with default parameters and “-Q 20” ^26^. Read counts were normalized by the edgeR trimmed mean of M-values method (v4.4.0). For principal component analysis, relative abundance of genes detected across all samples were calculated (gene CPM/total CPM per sample). Relative abundance was log_10_-transformed with a pseudocount of 10^-6^ before normalization to the mean across all samples. Principal components were computed on normalized relative abundance by singular value decomposition in Python (v3.12; NumPy v2.4, pandas v3.0). Data available at BioProject PRJNA1565440.

### Analysis of transcript abundance by RT-qPCR

For quantification of specific mRNA relative to genome copies, MasterPure™ Complete DNA and RNA Purification Kit (Biosearch Technologies) was used to extract total nucleic acids. The total extract was used directly for qPCR to quantify genome copies, and a portion was digested with TURBO DNA-free™ Kit (Invitrogen, ThermoFisher) followed by cDNA synthesis with the High-Capacity cDNA Reverse Transcription Kit (Invitrogen, ThermoFisher) before qPCR quantification as described above.

### Infection time course assay

Purified *Se* seeker cells were incubated with 65 mL of overnight *Ai* mono-culture (MOI: ∼50:1) for 10 minutes at room temperature to enable attachment. Coarse separation was performed to deplete unattached seeker cells via centrifugation at 6,000 × g for 10 minutes. The resulting infected host pellet was resuspended in fresh 37 °C TSY pre-conditioned in a 5% CO_2_ incubator. The resuspension was divided into triplicate 10 mL aliquots for each time point and incubated at 37 °C in a 5% CO_2_ incubator. At the 0-, 0.5-, 1-, 2-, 4-, and 8-hour time points, prior to stringent seeker cell removal (feeder enrichment protocol), a 0.5 mL qPCR aliquot was taken for quantification of host and *Se* genomes. Following stringent seeker cell removal from the remaining aliquot, the resulting feeder-enriched cell pellet was resuspended in RNAprotect, then pelleted again (15,000 × g at 4 °C for 10 minutes) and stored at -80 °C until RNA extraction by SeqCenter. Sequencing, read processing, and principal component analyses were performed as described above. Data available at BioProject PRJNA1565440. To generate normalized gene expression profiles across the infection time course, relative abundance was calculated for each gene within each sample. Then, mean relative abundance at each time point was divided by the relative abundance at the highest time point mean, yielding normalized relative gene expression values scaled to a maximum of 1. We clustered gene expression profiles using K-means initialization implemented with scikit-learn (v1.9.1, k = 6; Lloyd’s algorithm, k-means++ initialization, 100 random initializations, random_state = 0)^59^. The number of clusters (k=6) was chosen because cluster assignments remained stable under bootstrap resampling (mean adjusted Rand index ≈0.97 for k ≤ 6, compared with 0.905 at k=8), and the major gene-set associations were preserved relative to k=8.

### Immunoprecipitation-mass spectrometry (IP-MS)

To investigate protein interaction partners of core RNA polymerase subunit components and SlpA in both seekers and feeders, we employed C-terminal VSV-G tagged RpoD, RpoC, SlpA mutants for IP-MS. Mutants and WT *Se* co-cultures with *Ai* were grown to 1150 mL prior to separation (1 L for seeker enrichment, 100 mL for feeder). Separated samples were then pelleted and stored at -80 °C until processing. For processing, samples were thawed and resuspended in 1 mL of lysis buffer (20 mM Tris-HCl pH 7.5, 150 mM NaCl, 2% glycerol, 5 mM β-mercaptoethanol (BME), and 25 U/mL benzonase with protease inhibitor (Roche)). Samples were lysed by tip sonication (35% power, 6 × 15 s cycles, 5 s on, 1 s off, Qsonica Q500), and lysates clarified by centrifugation at 20,000 × g for 30 minutes. Clarified lysates were then mixed with 60 μL of prepared α-VSV-G agarose beads (Sigma-Aldrich) overnight at 4 °C. Samples were washed three times with 1 mL lysis buffer, three times with 1 mL lysis buffer without benzonase, and three times with 1 mL 100 mM ammonium bicarbonate buffer before overnight digestion by 100 ng trypsin. Digested peptides were collected and reduced with 1 mM Tris(2-carboxyethyl)phosphine hydrochloride (TCEP) at 37 °C for one hour. Alkylation was performed with 10 mM iodoacetamide for 30 minutes at RT. Peptides were acidified with TFA to 0.4% and applied to preconditioned MCX StageTips^60^. Samples were washed, eluted, dried, and analyzed by LC-MS/MS as described above. Following MaxQuant processing, potential contaminants and protein groups with fewer than 5 MS/MS spectra summed over both replicates in every experimental group were excluded from downstream analyses. Missing values were imputed from a log_2_-transformed normal distribution of intensities down-shifted by 1.8 SD from the mean and with a width of 0.3 SD via the previously described Perseus methodology with NumPy v2.4^58^. Proteins were then ranked by enrichment over cell state paired untagged controls (i.e. tagged feeder vs untagged feeder, tagged seeker vs untagged seeker).

### Chromatin immunoprecipitation and sequencing (ChIP-Seq)

ChIP-Seq was performed in *Se* and *Nl* using VSV-G tagged proteins expressed from their native loci. For *Se* experiments, strains expressing C-terminal VSV-G tagged SlpA, RpoD, or RpoC and an untagged control strain (*hph* only in a neutral site) were grown in co-cultures with host *Ai*. For RpoC, co-cultures were treated with 200 μg/mL rifampicin for 30 minutes prior to processing. Co-cultures were crosslinked with 1% formaldehyde for 30 minutes at room temperature with shaking before quenching with 250 mM glycine for 20 minutes. 100 mL of co-cultures was then used for feeder enrichment and stored at -80 °C. For *Nl*–*So* samples, *Nl* encoding VSV-G–SlpA or an untagged control strain (*hph* only in a neutral site) were grown in co-culture with *So*. Co-cultures were crosslinked, quenched, washed, and stored as above without separation. For processing, samples were lysed in lysis buffer containing 20 mM KHEPES pH 7.0, 50 mM KCl, 0.5 mM DTT, 10% glycerol, and protease inhibitor (Roche) via 8 × 10 minute cycles in a bioruptor (Diagenode). Clarified lysates were then mixed with 100 μL of prepared α-VSV-G agarose beads (Sigma-Aldrich) overnight at 4 °C. Samples were washed twice with 5 mL lysis buffer and once with 5 mL TE buffer before elution with 1% SDS in TE. Crosslinking was reversed at 65 °C overnight and DNA was prepared with a QIAquick spin column (Qiagen).

To prepare DNA for sequencing, libraries were generated with the NEBNext Ultra II library prep kit and sequenced paired-end, 2 × 151 bp on an Illumina MiniSeq or 2 × 142 bp on an Illumina MiSeq i100. Reads were adapter-trimmed and quality-filtered with fastp v0.23.4^61^ (--detect_adapter_for_pe -q 20 --length_required 30) and aligned with Bowtie2 v2.5.2^62^ (--very-sensitive -X 1000) to a combined epibiont–host reference. Duplicates were marked with SAMtools v1.19.2^63^. Paired, primary, non-duplicate epibiont alignments with MAPQ ≥ 20 were retained (view -f 2 -F 1804 -q 20). Peaks were called with MACS3 v3.0.4^64^ (callpeak -f BAMPE -g 864133 for *Se* or 705138 for *Nl*, -q 0.05 --keep-dup all) for each replicate and for pooled triplicates, against pooled controls of the same condition. A peak was called reproducible if a triplicate pooled peak appeared in at least two individual replicates; MACS3 fold enrichment was taken at the summit. Each summit was assigned to the nearest gene starting 1–300 bp downstream on its strand (promoter peak), to the gene containing it (intragenic), or to the nearest gene within 3 kb (other). For visualization, coverage tracks were generated with deepTools v3.5.6 ^65^. For each replicate, bamCoverage was run on the deduplicated, properly paired, MAPQ ≥ 20 epibiont alignments with fragment extension in 10-bp bins, normalized to 1× genome coverage (RPGC; effective genome size equal to the epibiont chromosome length, 864,133 bp for *S. epibionticum* and 705,138 bp for *N. lyticus*). The three replicate tracks of each condition were averaged with equal weight using deepTools bigwigAverage (10-bp bins). BingoViewer software was used for BigWig visualization (v2.14.0, peak outlines on, smoothness: 10, bin size: 1, https://github.com/billy-ngo/bingo-genome-viewer). Motif analysis on SlpA–V and RpoD–V was performed by extracting ± 100 bp around the summit of promoter peaks with MACS3 fold enrichment greater than 2. Motifs were identified with MEME v5.5.9 (-mod zoops -nmotifs 5 -minw 6 -maxw 30 -dna)^66^. Data available at BioProject PRJNA1565440.

### Recombinant protein purification

Plasmids, synthetic DNA fragments and primers used in this work are provided in Supplemental Table 6. Synthetic DNA fragments were obtained from Twist Bioscience and primers from Integrated DNA Technologies. Plasmid pET28a::*sfhA^NTD^* (residues 31–167) was generated using Gibson assembly and pET28a::*slpA* (residues 2–350) was ordered from Twist Bioscience. Each plasmid introduces an N-terminal 6 × His tag. Plasmids were verified by nanopore sequencing before transformation into *E. coli* DH5α for propagation and plasmid isolation via mini-prep (Qiagen). Purified plasmids were subsequently transformed into *E. coli* BL21(DE3) for recombinant protein expression. For protein expression, overnight cultures of *E. coli* were sub-cultured at a 1:100 ratio into LB supplemented with kanamycin, grown aerobically at 37 °C and 220 rpm until they reached an optical density at 600 nm (OD600) of 0.4–0.8 and then induced with 0.1 mM isopropyl β-D-1-thiogalactopyranoside (IPTG) at 18 °C overnight. Cells were harvested by centrifugation at 6000 × g for 30 minutes and resuspended in lysis buffer (500 mM NaCl, 50 mM Tris-HCl, pH 7.5, 5 mM imidazole, 0.1% Triton X-100, 0.5 mg/mL lysozyme, protease inhibitor without EDTA tablet (Roche) and 1 mU benzonase). Cells were lysed using sonication and cellular debris removed by centrifugation at 20,000 × g for one hour. For SlpA, clarified lysate was incubated with Ni-NTA agarose (Qiagen) for 30 minutes, then loaded onto a gravity column. Resin was washed with 10 mL of buffer A (500 mM NaCl, 50 mM Tris-HCl, pH 7.5, 10 mM imidazole) and eluted with buffer A with 500 mM imidazole. For the N-terminal SfhA domain (H_6_−SfhA^NTD^), clarified lysate was loaded onto a 1 mL HisTrap FF column on an AKTA fast protein liquid chromatographer (FPLC, Cytiva). The column was washed with 10 mL of buffer A, and eluted with a linear gradient from 10 to 500 mM imidazole. Protein purity was assessed by SDS-PAGE and Coomassie staining. Fractions with high purity were concentrated using 10 kDa cut-off Amicon filters and further purified by FPLC using a Superose 6 Increase 10/300 GL (Cytiva) equilibrated with sizing buffer (500 mM NaCl, 50 mM Tris-HCl pH 7.5). Protein purity was confirmed with SDS-PAGE and Coomassie staining, and concentrated fractions with high purity were aliquoted, flash frozen in liquid nitrogen, and stored at -80 °C until use.

### Electrophoretic mobility shift assays

Sequences for selected WT promoter regions (*SEML1_0263, 294, 329*) and -10, -35, and -10/-35 element mutations in the *SEML1_0263* promoter were ordered as gBlocks from IDT (Coralville, IA) (See Supplemental Table 6). Fragments were then PCR amplified with a primer containing a 5’ Cy5 modification synthesized by IDT. EMSA mixes were made by combining varying concentrations of purified 6 × His–SlpA (see protein purification) with Cy5 labelled dsDNA fragments in 50 mM Tris-HCl pH 8.0, 50 mM NaCl, 5 mM MgCl_2_, 4% glycerol, and 1 μg poly(dI-dC) for 20 minutes at RT before loading into a 5% TBE polyacrylamide native gel (Bio-Rad). Gels were run at 150 V for 60 minutes in a cold room and fluorescence was visualized via an iBright 1500 Imaging system (Invitrogen/Thermo Fisher Scientific).

### Riboswitch design and validation

To develop genetic tools for inducible expression in Saccharibacteria, we utilized sequences from synthetic riboswitches designed for universal application in diverse bacteria^30^. Theophylline inducible riboswitches were inserted between a strong promoter (*Nl tuf* promoter) and a codon-optimized nanoluciferase gene^67^ on a linear cassette for transformation into a neutral site in *Se*. Mutants were induced with theophylline at 0, 0.22, 2.2, or 22 mM and nanoluciferase levels were measured by Nano-Glo assay kit (Promega). qPCR was used to quantify *Se* for per-cell normalization of luminescence for analysis.

### SlpA induction transcriptomics

Co-cultures of a mutant *Se* expressing N-terminally VSV-G tagged SlpA under native control (V–SlpA) or under theophylline inducible expression via riboswitch E and the *tuf* promoter from *Nl* at the native site (*tuf*-*rbswE*-V–SlpA) were grown with 0.2 mM theophylline. Co-cultures were then washed with media to remove excess theophylline and split into fresh TSY containing either 5 or 0 mM theophylline. Samples were collected 24 hours post-treatment in RNAprotect and sent for processing by SeqCenter. Sequencing, read processing, and normalization were performed as described above. Statistical analysis of differentially enriched transcripts was performed with Welch’s t-test including Benjamini–Hochberg FDR correction with a filter of >2-fold difference between sample types. Data available at BioProject PRJNA1565440.

### *Se* growth competition assays

Growth competition assays were used to determine the fitness impact of inactivating *sfhA*. Mutant *Se* strains were generated carrying *ΔsfhA::hph* or *hph* only at a neutral site (*Se hph*); *sfhA::hph* mutants were whole-genome sequenced to validate no other mutations were present. To initiate assays, 350 mL of *Se ΔsfhA*::*hph* and *Se hph* in separate co-cultures with *Ai* were passed through a 0.45 μm pore size filter to isolate seeker cells. Seeker cells were pelleted and resuspended in 1 mL of TSY. Seeker cell concentrations in the samples were estimated using flow cytometry by measuring *Se* particles per second using the same gating strategy described in Supplemental Fig. 1C. Seekers were then normalized across samples by dilution with TSY as needed. Competition assay cultures were established by combining 0.5 mL of *Ai* overnight culture with 4.5 mL TSY and 10 μL from each normalized seeker cell suspension. The cultures were then incubated at 37 °C in a 5% CO_2_ incubator, with passaging every 48 hours by 1:5 dilution into fresh TSY amended with 1/10^th^ volume fresh overnight culture of *Ai.* One mL samples were collected every 24 hr, pelleted by centrifugation at 15,000 × g for 20 minutes, and stored at -20 °C until processing for qPCR-based quantification of *Se* populations. To quantify *ΔsfhA::hph Se*, amplification primers targeted the inserted hygromycin resistance gene sequence and native genomic sequence adjacent to the resistance gene.

### Immunogold-labeling electron microscopy

Co-cultures of *Ai* and *Se* expressing N-terminal VSV-G tagged SfhA from the native locus or an untagged control strain underwent feeder cell enrichment prior to resuspension in phosphate-buffered saline (PBS). Immunogold labeling was performed as previously described^68^. Briefly, a 7-µl aliquot of bacterial suspension was applied to a carbon-coated nickel grid and washed with PBS containing 1% bovine serum albumin (BSA). Grids were then incubated with α-VSV-G rabbit primary antibody (1:50 dilution in PBS containing 1% BSA, Millipore Sigma, Cat#V4888-200UG) for 1 hr 40 min, washed with PBS, and subsequently incubated with 6 or 12 nm gold-conjugated α-rabbit goat secondary antibody (1:20 in PBS, 1% BSA, Jackson ImmunoResearch, Cat#111-195-144; Cat#111-205-144) for 1 hr. After incubation, samples were washed five times with sterile water, negatively stained with 1% uranyl acetate, and examined using an FEI T12 transmission electron microscope.

### SfhA N-terminal domain binding assays

Immunofluorescence quantification by flow cytometry was used to assess binding of the purified SfhA N-terminal domain (H_6_−SfhA^NTD^). Overnight cultures of *A. israelii* F0345, *A. israelii* ATCC12102, *A. massiliensis* F0489, *A. oris* MG1*, A. johnsonii* F0510*, S. odontolytica* F0309, *S. odontolytica* XH001 were normalized to an OD600 of 1.0. 1 mL of normalized cultures were incubated with 1 μg (285 nM) of purified H_6_−SfhA^NTD^ or no protein (control) in PBS + 0.5% BSA for 30-minute incubation at 37 °C followed by 3 × 1 mL PBS + 0.5% BSA washes. An α-His PE-conjugated antibody (Bio-Techne, R&D Systems) was added to all samples at a 1:100 dilution before 30-minute incubation at RT. Samples were washed 2 × 1 mL with PBS + 0.5% BSA, then 2 × 1 mL with 0.22 μm filtered PBS before fluorescence quantification (PE-H) via flow cytometry (Symphony A1, BD) (see Supplemental Fig. 4D for gating strategy). Bacterial cell mean fluorescence (PE-H, *n* = 50,000 cells) in the staining condition was divided by that of the control condition.

### *Se* host compatibility testing

To measure the viability of *Se* on various candidate host species, seeker cells were isolated from 100 mL of *Se*–*Ai* co-culture grown in BHI at 37 °C in a CO_2_ incubator. Resulting seeker cells were resuspended in 1 mL TSY. Overnight cultures of the candidate host species were diluted 1:10 in fresh BHI and 30 μL of seeker cells added in triplicate. A 1 mL aliquot for qPCR quantification of *Se* genomes was taken immediately after infection and after 48 hours incubation at 37 °C in a CO_2_ incubator by pelleting at 15,000 × g for 20 minutes and stored at - 20 °C until processing. The growth ratio was calculated by dividing the final *Se* copy number by the initial copy number.

### Bioinformatic analyses

For *Nl* and *Se* ortholog identification, OrthoFinder^69^ (v3.1.4) was run with default parameters on the *Se* and *Nl* proteomes. The resulting output contained 489 pairings and 36 orthogroups containing more than one protein per species that required additional resolving. Gene locus synteny was used to resolve the remaining orthogroups to 1:1 pairings (comparing ± 5 genes flanking a candidate gene). Proteins encoded in the *Se* and *Nl* genomes were assigned to functional categories on the basis of a comprehensive annotation of the *Se* genome employing sequence- and structure-based approaches^8^. To identify candidate adhesins, the genomes of *Se* and *Nl* were analyzed to identify candidate surface-anchored proteins, and these were manually curated to eliminate those with predicted extracellular enzymatic domains and those that comprise T4P.

To identify SfhA orthologs, an initial BLAST analysis was performed with the *Se* SfhA protein sequence against all high-quality Patescibacteria genomes in the GTDB (10,978 genomes, blastp, BLOSUM62, E-value ≤ 10^-3^)^32,70^. To analyze the domain architecture of these proteins, we used AlphaFold3 to generate structural predictions for the top 100 BLAST hits^71^. For distribution analysis of SfhA and SlpA, the extracted genomes were further curated for completeness by BLAST-based screening for presence of 21 conserved marker genes (RpoA, RpoB, RpoC, RpoD, EF-Tu, EF-G + 15 ribosomal proteins from Hug et al. 2016^72^) resulting in 9,065 Patescibacteria genomes. To determine the distribution of SfhA proteins containing *Se*-like or Ig-like NTDs, the curated genomes were queried with SfhA protein sequences from *Se* and *S. aalborgensis* MFFLLGPA_00299 (GCA_000392435.1, the top *Se* hit from the initial BLAST containing an Ig-like NTD) (blastp, BLOSUM62, E-value ≤ 10^-5^). Genomes containing a hit with either protein were considered to have an SfhA ortholog (blastp, BLOSUM62, E-value ≤ 10^-5^). For sequence diversity analysis of SfhA *Se*-like and Ig-like N-terminal domains (NTD), a single SfhA ortholog was extracted from each unique species resulting in 680 *Se*-like and 231 Ig-like representative proteins. These were aligned (MAFFT v7.525 L-INS-I, mafft --localpair --maxiterate 1000) to assess residue level conservation^73^.

For SlpA distribution analyses, an AlphaFold3 generated structure of *Se* SlpA was used to search for structurally similar proteins using Foldseek (Release 10)^74^. AFDB50 hits were extracted, and the target organism phylogeny was assigned by GTDB (R232)^32^. Analysis of SlpA prevalence in Patescibacteria was performed by using SlpA from *Se* as a BLAST query of curated Patescibacteria genomes selected from the GTDB as described above (blastp, BLOSUM62, E-value ≤ 10^-5^)^70^. To remove false positives such as RpoD, all SlpA hits were subjected to a reciprocal BLAST (blastp, BLOSUM62) against the entire *Se* proteome. Genomes were considered to contain an SlpA ortholog only if the reciprocal search returned SlpA as the top hit. Sequence conservation of SlpA orthologs in Saccharibacteria was assessed by using MAFFT as described above to construct a multiple sequence alignment of 1,908 orthologous sequences identified by BLAST^73^. We used the consensus sequence of Saccharibacteria SlpA generated from this analysis to derive a consensus structural model with AlphaFold3, and mapped conservation at each position onto the structure in ChimeraX^75^.

## Supplemental Figure Legends

**Supplemental Table 1. Proteomic data from separation of feeder and seeker cells.** Proteomics data from feeder or seeker enriched samples of *Se–Ai* (sheet 1) and *Nl–So* (sheet 2) co-cultures, related to Figure 1. Seeker-associated genes are highlighted in blue (light blue, non-significant; dark blue, significant at adjusted p < 0.05). Imputed values are shown in gray. Mean log₂-transformed relative protein abundance in seekers and feeders is shown, calculated from mass spectrometry intensity values (*n* = 4 biological replicates). Individual replicate values are also shown. Orthologous proteins identified between *Se* and *Nl* by OrthoFinder are shown in sheet 3.

**Supplemental Table 2. Transcriptomics data related to Figures 2 and 3**.

Transcriptomics data related to Figures 2 and 3.

Sheet 1: Transcriptomics data from the time course analysis of synchronized *Se* feeders. Relative expression normalized to the highest expression time point (mean of *n* = 2–3 biological replicates per time point) is shown alongside the assigned k-means expression profile number (see main text). Raw counts per million (CPM) values for each replicate are also shown.

Sheet 2: Transcriptomics data from *Se–Ai* co-cultures following separation into feeder or seeker enriched samples. Fold changes (log₂FC), p-values, and adjusted p-values were calculated from n = 4 biological replicates. Per-gene CPM values for each replicate are shown.

Sheet 3: Transcriptomics data from *Nl–So* co-cultures following separation into feeder or seeker enriched samples. Fold changes (log₂FC), p-values, and adjusted p-values were calculated from n = 4 biological replicates. Per-gene CPM values for each replicate are shown.

Sheet 4: Transcriptomics data from *Se* expressing SlpA under theophylline inducible riboswitch control, following SlpA induction or depletion. Fold changes (log₂FC), p-values, and adjusted p-values were calculated from *n* = 2 biological replicates. Per-gene CPM values for each replicate are shown. Genes belonging to the SlpA regulon, as determined by ChIP-seq (see Methods), are also indicated in column K.

Sheet 5: Transcriptomics data from a non-inducible control *Se* mutant following addition or depletion of theophylline. Fold changes (log₂FC), p-values, and adjusted p-values were calculated from *n* = 2 biological replicates. Per-gene CPM values for each replicate are shown. Genes belonging to the SlpA regulon, as determined by ChIP-seq (see Methods), are also indicated in column K.

**Supplemental Table 3. Immunoprecipitation–mass spectrometry reveals differential interaction of SlpA, RpoD, and RpoC with RNA polymerase subunits in feeders and seekers.**

Immunoprecipitation–mass spectrometry (IP-MS) data from SlpA–V, RpoD–V, and RpoC–V experiments in both *Se* feeders and seekers, related to Figure 3. Average enrichment (log₂(bait/untagged), *n* = 2 biological replicates) is shown, with proteins ranked from most (rank: 1) to least enriched over the untagged control. Imputation was performed on log₂-transformed intensities. Raw intensity values for each replicate are shown. Each sheet contains the cell state and the data for the bait and its corresponding untagged sample. V, VSV-G epitope.

**Supplemental Table 4. Chromatin immunoprecipitation–sequencing with SlpA, RpoD, and RpoC identifies binding peaks across the Saccharibacterial genome.**

Chromatin immunoprecipitation sequencing (ChIP-seq) data related to Figures 3 and 5. Each row represents an identified peak, with its gene assignment, location relative to that gene (Type, Distance), summit genome coordinates, and mean MACS3 fold enrichment over an untagged control sample (*n* = 3 biological replicates). The *Se* SlpA–V, *Se* RpoD–V, and *Nl* SlpA–V sheets additionally indicate whether the canonical -35 and -10 motifs were identified at the peak. V, VSV-G epitope.

**Supplemental Table 5. Foldseek analysis of SlpA reveals widespread distribution in Patescibacteria.**

Top 1000 Foldseek hits in the AFDB50 using *Se* SlpA as a query (protein structure predicted by AlphaFold3). Phylum assignment by GTDB (R232) shown alongside each hit. Query coverage, target coverage, and sequence identity colored by highest (green) to lowest (white).

**Supplemental Table 6. Strains, primers, transforming DNA, and EMSA fragments used in this study.**

**Supplemental Table 7. Materials, equipment, software, and other key resources used in this study.**

**Supplemental Movie 1.**

Phase and fluorescence live cell time lapse microscopy of *Ai* in co-culture with mutant *Se* constitutively expressing sfGFP. White box indicates region shown in Fig. 1B. Time indicated as hr:min in bottom left. Scale bar 2 μm.

**Supplemental Movie 2.**

Phase and fluorescence live cell time lapse microscopy of *Ai* in co-culture with mutant *Se* constitutively expressing sfGFP. Time indicated as hr:min in bottom left. Scale bar 2 μm.

**Supplemental Movie 3.**

Phase and fluorescence live cell time lapse microscopy of *Ai* in co-culture with mutant *Se* constitutively expressing sfGFP. Time indicated as hr:min in bottom left. Scale bar 2 μm.

**Supplemental Movie 4.**

Phase and fluorescence live cell time lapse microscopy of *So* in co-culture with mutant *Nl* constitutively expressing sfGFP. Time indicated as hr:min in bottom left. Scale bar 2 μm.

**Supplemental Movie 5.**

Phase and fluorescence live cell time lapse microscopy of *So* in co-culture with mutant *Nl* constitutively expressing sfGFP. Time indicated as hr:min in bottom left. Scale bar 2 μm.

**Supplemental Movie 6.**

Phase and fluorescence live cell time lapse microscopy of *Ai* in co-culture with mutant *Se* constitutively expressing sfGFP and mCherry fused to SfhA at the native locus corresponding to Fig. 4C. Time indicated as hr:min in bottom left. Scale bar 2 μm.

**Supplemental Movie 7.**

Phase and fluorescence live cell time lapse microscopy of *Ai* in co-culture with mutant *Se* constitutively expressing sfGFP and mCherry–SfhA. Time indicated as hr:min in bottom left. Scale bar 2 μm.

---

**Supplemental Figure 1.**
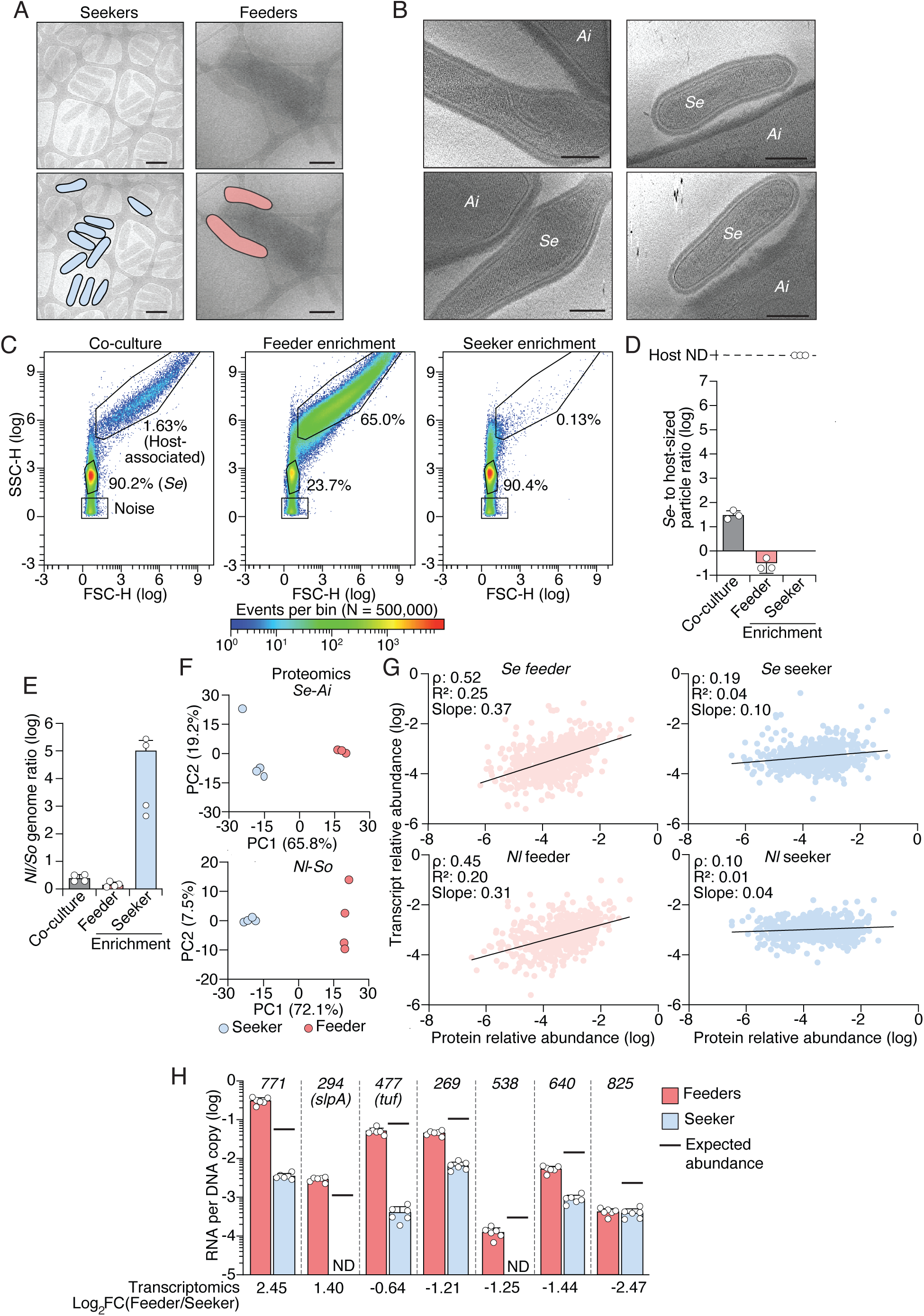
Separation of Saccharibacteria seekers and feeders reveals phenotypically distinct states. A) Representative cryo-electron micrographs of *Se* seekers (left) and *Se* feeders attached to host *Ai* (right); masks used for cell area quantification are shown (bottom). Scale bar 500 nm. B) Electron tomogram reconstructions from cryoET showing *Se* feeder cells attached to host *Ai* cells (left) and unattached *Se* seeker cells (right). Scale bar 200 nm. C) Representative flow cytometry dot plots and gating strategy used for quantification of *Se*–*Ai* co-cultures before (co-culture) and after enrichment for the indicated populations. Axes indicate side scatter height (SSC-H) and forward scatter height (FSC-H). D) Separation efficiency of *Se*–*Ai* co-cultures determined by flow cytometry following subtraction of noise measured in a PBS-only sample (see Methods). Data represent means ± SD (*n* = 3 biological replicates). E) qPCR quantification of *Nl* and *So* genomes before (co-culture) and after enrichment for the indicated populations. Data represent means ± SD (*n* = 3 biological replicates). F) Principal component analysis of relative protein abundance obtained from *Se* (top) and *Nl* (bottom) feeder and seeker enriched samples. *n* = 4 biological replicates. G) Comparison of relative transcript and protein abundance (average values, *n* = 4 biological replicates) in *Se* (top) and *Nl* (bottom) following feeder (left) or seeker (right) enrichment. Pearson ρ correlation analysis was performed on all genes detected in both the transcriptomics and proteomics datasets. H) RT-qPCR quantification of the indicated transcripts in *Se* feeder and seeker samples, normalized to genome copies determined by qPCR on the same total nucleic acid extract. Expected abundance was calculated by multiplying the feeder average RNA per DNA value by the fold change predicted by transcriptomics, assuming equal per-cell levels of RNA in feeders and seekers. Data represent means ± SD (*n* = 6 biological replicates).

**Supplemental Figure 2.**
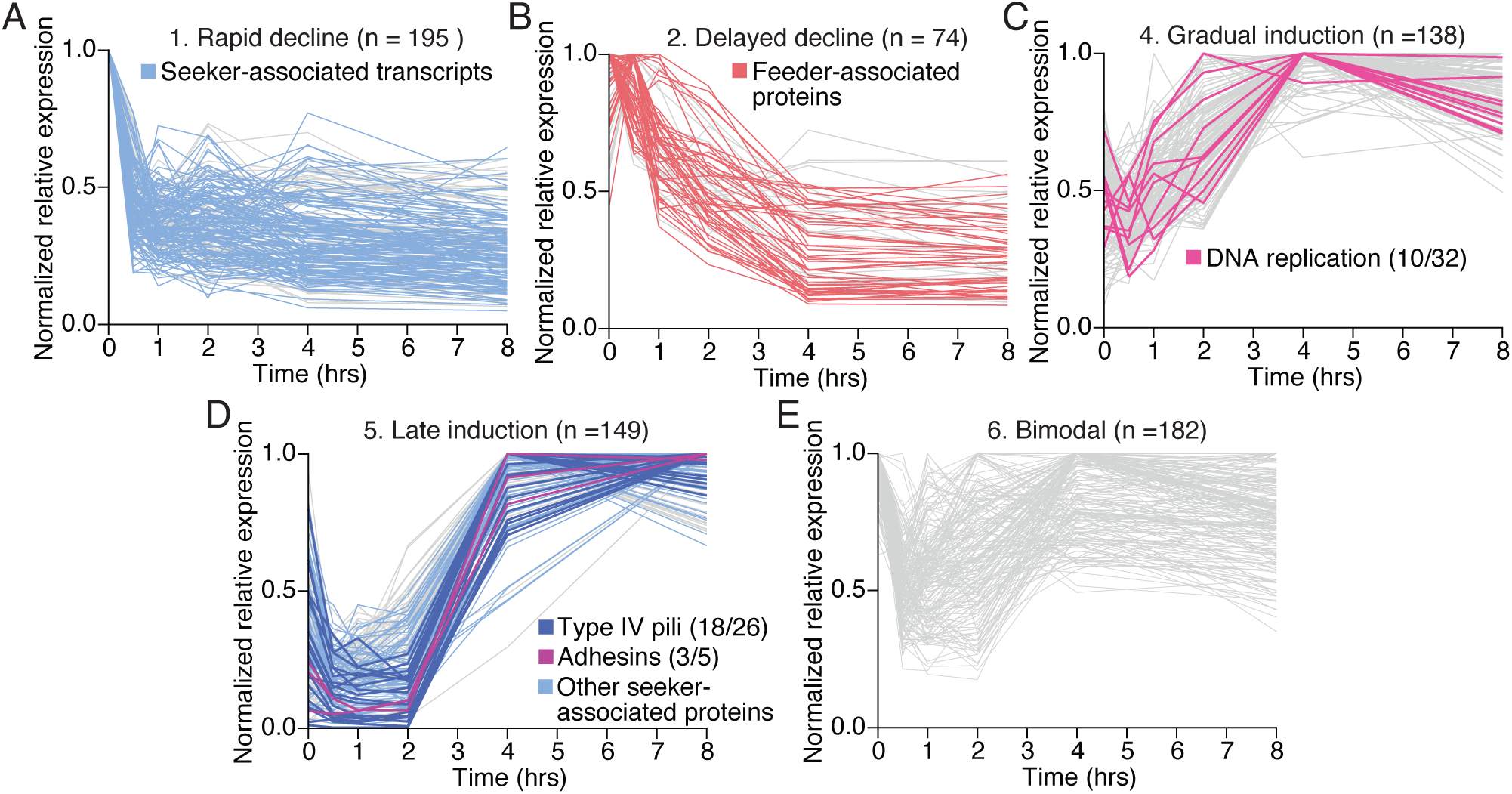
Time-resolved epibiont infection transcriptomic analysis identifies gene expression profiles. A–E) Normalized expression levels of individual genes clustered by k-means analysis into expression profile 1 (A), 2 (B), 4 (C), 5 (D) or 6 (E). Highlighted are (A) seeker-associated genes (significant genes with average log₂FC (feeder/seeker) < –1 in *Se* separation transcriptomics); (B) feeder-associated proteins (proteins with average log₂FC (feeder/seeker) > 0 in *Se* separation proteomics); (C) replication-associated proteins (10 of 32 identified in the *Se* genome); and (D) type IV pilus (T4P), adhesins and other seeker-associated proteins (proteins with average log₂FC(feeder/seeker) < 0 in separation proteomics). All non-highlighted genes that do not fit the categories are shown in gray.

**Supplemental Figure 3.**
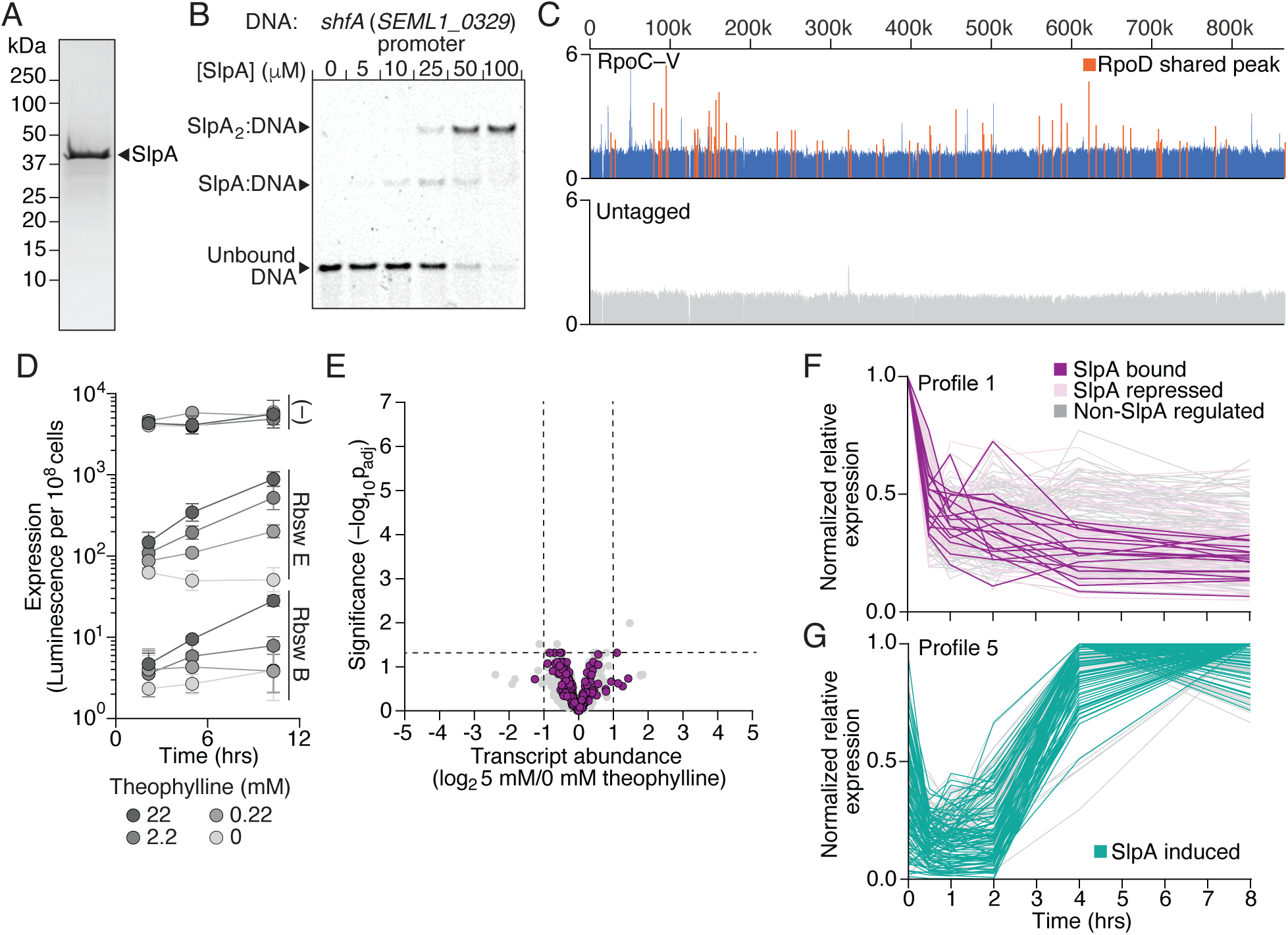
SlpA represses gene expression by binding to canonical promoter elements. A) Coomassie-stained SDS-PAGE analysis of recombinant 6 × His–SlpA purified from *E. coli* by nickel affinity and size exclusion chromatography (see Methods). B) EMSA using varying concentrations of recombinant 6 × His–SlpA incubated with a Cy5-conjugated dsDNA fragment containing the wild-type promoter region of *sfhA* (*SEML1_0329*). C) Genome-wide map of normalized average read counts (*n* = 3) obtained from α-VSV-G-based ChIP-seq analysis of *Se* expressing RpoC–V from its native locus (top) or of untagged *Se* carrying *hph* (bottom). RpoC–V peaks shared with RpoD–V are highlighted (orange; any promoter region peak with MACS3 fold enrichment > 1, 61/71 RpoC promoter peaks overlap with RpoD). D) Nanoluciferase expression analysis of riboswitch induction efficiency in *Se*–*Ai* co-cultures incubated with 0, 0.22, 2.2, or 22 mM theophylline. Mutant *Se* carried a *tuf* promoter followed by riboswitch B, riboswitch E, or no riboswitch (–) and a nanoluciferase coding sequence^30^. Luminescence was measured over time and normalized per cell by qPCR quantification of *Se* genomes. *n* = 2 biological replicates per sample per condition. E) Volcano plot indicating transcript fold changes in *Se* expressing V–SlpA under native control (lacking a riboswitch) grown for 24 hours with 0 or 5 mM theophylline. Average fold change and p-values calculated from 2 biological replicates. Genes located downstream of promoter peaks in the SlpA–V ChIP-seq data (MACS3 fold enrichment ≥ 2), along with genes in the same operons, were considered part of the SlpA regulon (see Methods). All SlpA regulon genes are highlighted. Dashed lines indicate p < 0.05 and ||log₂FC|| > 1. F, G) Normalized expression levels of individual genes clustered into expression profile 1 (F) or 5 (G). Genes associated with an SlpA–V ChIP-seq peak at their promoter (SlpA bound) and genes with decreased expression upon SlpA induction in the riboswitch V–SlpA mutant (SlpA repressed) are indicated in (F), and genes with increased expression upon SlpA induction in the same mutant are indicated in (G).

**Supplemental Figure 4.**
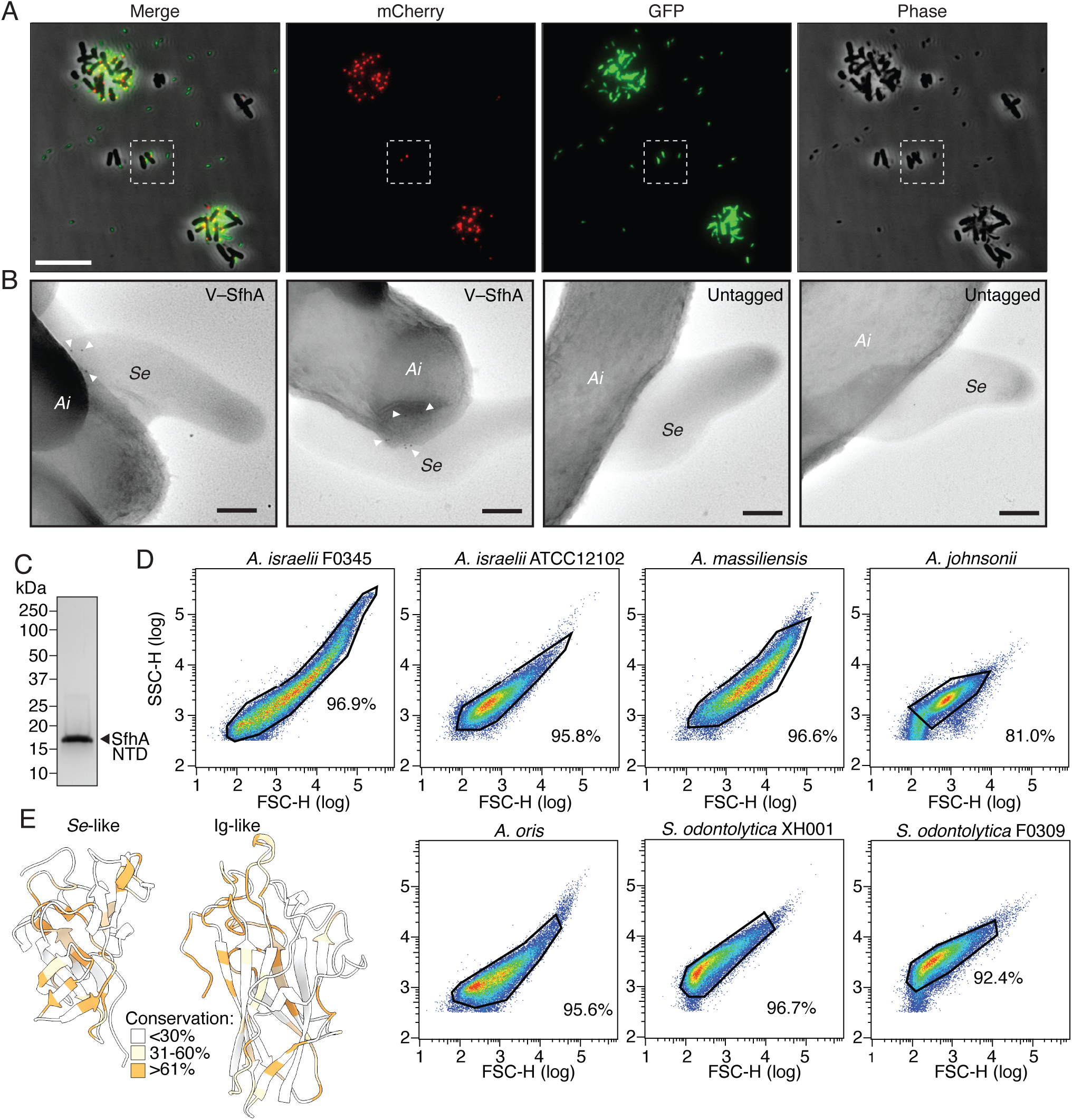
Identification of SfhA as a host binding adhesin expressed by feeder cells. A) Phase and fluorescence microscopy of mutant *Se* expressing constitutive sfGFP and mCherry–SfhA in co-culture with host *Ai*. Dashed white box indicates region shown in Fig. 4D. Scale bar 10 μm. B) Negative stain transmission electron micrographs of *Se* expressing V–SfhA (top) or untagged *Se* (bottom) attached to host *Ai*, stained with α-VSV-G rabbit antibodies followed by α-rabbit goat antibodies conjugated to 6 nm gold particles. Duplicate magnified insets are shown; arrows (bottom) indicate gold nanoparticles. V, VSV-G epitope. Scale bar 100 nm. C) Coomassie-stained SDS-PAGE analysis of recombinant 6 × His–SfhA^NTD^ purified from *E. coli* by nickel affinity and size exclusion chromatography. D) Representative flow cytometry dot plots and gating strategy used for the SfhA^NTD^ host binding assay shown in Fig. 4I. Mean PE-H fluorescence was calculated for all cells within each gate. Axes indicate side scatter height (SSC-H) and forward scatter height (FSC-H). E) AlphaFold3-predicted structural models of representative SfhA N-terminal domains. *Se*-like SfhA NTD from *Se* (left) and Ig-like SfhA NTD from *S. aalborgensis* MFFLLGPA_00299 (right). Residues colored by conservation across representative SfhA orthologs (n = 680 *Se*-like, n = 231 Ig-like).

## Notes

https://www.ncbi.nlm.nih.gov/bioproject/PRJNA1565440

https://www.youtube.com/playlist?list=PLG1AKJZ5zR7U

### Competing Interest Statement

The authors have declared no competing interest.

